# Nasopharyngeal colonization by *Klebsiella pneumoniae* promotes gastrointestinal carriage

**DOI:** 10.64898/2026.12.11.773292

**Authors:** Rina Matsuda, A. Scott Bray, Nathanael Mathew, Alfredo Calderon-Macedo, Noah Bassinger, Mohamed R. Kady, George I. Balazs, Brian W. Simons, Matthew K. Waldor, Kathryn A. Patras, Karthik Hullahalli, Robert A. Britton, Caitlyn L. Holmes

## Abstract

*Klebsiella pneumoniae* (Kp) is a leading cause of virulent, multidrug-resistant infections. While the intestine is a major reservoir for colonization prior to systemic spread, factors that promote gut carriage are incompletely understood. Kp also colonizes the human nasal cavity, yet the contribution of nasal carriage to gut colonization and disseminating infection remains unstudied. Here, we show that nasal colonization by hypervirulent Kp supports gastrointestinal carriage in a murine model. Oral pipette feeding of Kp induced persistent nasal and intestinal colonization for up to four weeks. Lineage tracing of barcoded bacteria revealed that nasal and intestinal populations were similar, with few clones founding each site. Bypassing nasal inoculation with small-volume feeding of an equivalent dose reduced gut carriage, and large-volume intranasal inoculation was sufficient for sustained nasal and intestinal colonization. Finally, bacterial capsule was required for colonization of both sites. These observations reveal the nasal cavity as an unappreciated niche for Kp that promotes gastrointestinal carriage, informing interventions to mitigate infections.

**Summary:** The intestinal reservoir is a major source for disseminated *Klebsiella pneumoniae* infection. Here, Matsuda et al. report that nasal colonization by hypervirulent *Klebsiella* promotes gastrointestinal carriage in a murine model, highlighting the nasal cavity as a key primary site enabling disseminated disease.

## Introduction

*Klebsiella pneumoniae* (Kp) is among the most prevalent lethal bacterial pathogens, causing about 790,000 deaths per year globally and posing an immense threat to human health due to very high and increasing rates of multi-drug resistance^1^. Classified as a priority pathogen by the World Health Organization and Centers for Disease Control and Prevention, the prevalence of antibiotic resistant Kp infection in critically ill intensive care patients highlights the urgent need for interventions to prevent life-threatening disease. Kp is a significant cause of healthcare-associated infections including bacteremic pneumonia with case fatality rates of 20-60%^2–4^. Therefore, understanding how Kp establishes infection in the airway is critical to prevent severe pneumonia in high-risk patient populations.

A major risk factor for Kp infection is carriage in the gastrointestinal (GI) tract. Kp is a member of the gut microbiota with carriage rates ranging from 5-25%^5–7^, and individuals with intestinal carriage are 4 to 6 times more likely to develop secondary infections such as pneumonia and bloodstream infections^6,7^. Importantly, the strains colonizing the gut and causing infection match in about 80% of cases, highlighting the importance of the intestine as a reservoir for Kp infection^6,7^. Despite the key role of the GI carriage in promoting invasive infection, mechanisms that support Kp gut colonization are incompletely understood.

Kp colonizes the nasal cavity in 1-20% of humans^8–12^, yet the contribution of nasal carriage to infection of secondary sites is uncharacterized. The nasal cavity is a major reservoir site from which many bacterial pathogens, including *Staphylococcus aureus*, *Streptococcus pneumoniae,* and *Haemophilus influenzae*, disseminate to cause systemic disease^13–16^. Since contents of the nasal cavity are constantly swallowed into the GI tract^17–20^, we hypothesized that Kp may transit from the nasal passages to the intestine to establish colonization.

Murine models have revealed key insights into how Kp establishes colonization of the intestine. Orogastric gavage is widely used to initiate Kp intestinal carriage, typically requiring antibiotic pre-treatment to induce susceptibility to colonization^21–23^. Recently, oral pipette feeding was shown to facilitate long-term colonization of the intestine without the need for antibiotics^24^, enabling investigation of bacterial factors promoting Kp colonization in an unperturbed gut environment that more closely mimics the natural route of bacterial inoculation^25–28^. However, the mechanisms by which pipette feeding enhances Kp GI colonization without antibiotic treatment are unknown. Orogastric gavage directly inoculates bacteria into the stomach, bypassing the mouth, pharynx, and esophagus. In contrast, pipette feeding delivers Kp into the mouth, raising the possibility that seeding of a bacterial niche in the oropharynx or adjoining nasopharynx promotes intestinal colonization.

Here, we investigated how Kp colonization of distinct sites in the upper airway impacts intestinal carriage in mice. Using a pipette feeding model, we show that Kp establishes long-term colonization of the nasopharynx. We used barcoded bacteria and lineage tracing analytics to track Kp dissemination over time from the nasal cavity to the GI tract. Using several models of oral and intranasal inoculation, we demonstrate that nasal colonization is required and sufficient for intestinal carriage. Finally, we confirmed that Kp bacterial capsule promotes nasal cavity colonization. Together, our data indicate that nasal and intestinal populations of Kp are nearly identical, and that nasal colonization is necessary and sufficient for gut carriage. This work reveals the nasal cavity as a previously unappreciated site of Kp colonization that promotes intestinal pathogen carriage.

## Results

### *Klebsiella* colonizes the nasal cavity, esophagus, and trachea following oral pipette feeding

Feeding mice Kp via oral pipette facilitates the pathogen’s ability to robustly colonize the intestine^24^, while orogastric gavage typically depends on antibiotic pre-treatment to reliably result in colonization^21–23^. We hypothesized that pipette feeding seeds a bacterial niche in the upper GI tract or airway that promotes intestinal colonization. To define anatomic sites colonized by the Kp strain KPPR1, we administered Kp by pipette feeding in two doses of 50μL and quantified bacterial burdens throughout the GI and respiratory tracts. At 28 days post-infection, Kp persistently colonized the nasal cavity in 73% (19/26) of mice as measured by nasal lavage (Fig. 1A; Supplemental Video 1). In colonized mice, we detected Kp in the cecum, esophagus, and trachea. 50% of animals also sustained lung colonization without disease symptoms (Fig. 1B). Previous studies detected Kp in oropharyngeal lavages following pipette feeding^24^. In independent experiments using swabs to collect bacteria from live animals, we found Kp in the pharynx/esophagus (referred to as “esophageal swab”) of 67% (10/15) of animals. Surprisingly, Kp was rarely detected (2/15) in the oral cavity of the same mice (Fig. 1C), indicating that the mouth is not a long-term niche for Kp despite being the primary site of inoculation. Bacterial burdens in the nasal passages, esophagus, and trachea correlated with cecal burdens (Fig. 1D-F), suggesting that establishment of robust colonization in the upper airway and GI tract is associated with the level of Kp carriage in the cecum. Immunofluorescence microscopy revealed large Kp aggregates in the distal nasopharynx, as well as colonization along the mucosa of the nasopharynx and trachea. Little to no Kp was found in the turbinates of the nasal cavity, indicating highly localized colonization of the nasopharynx and trachea (Fig. 1G).

**Figure 1.**
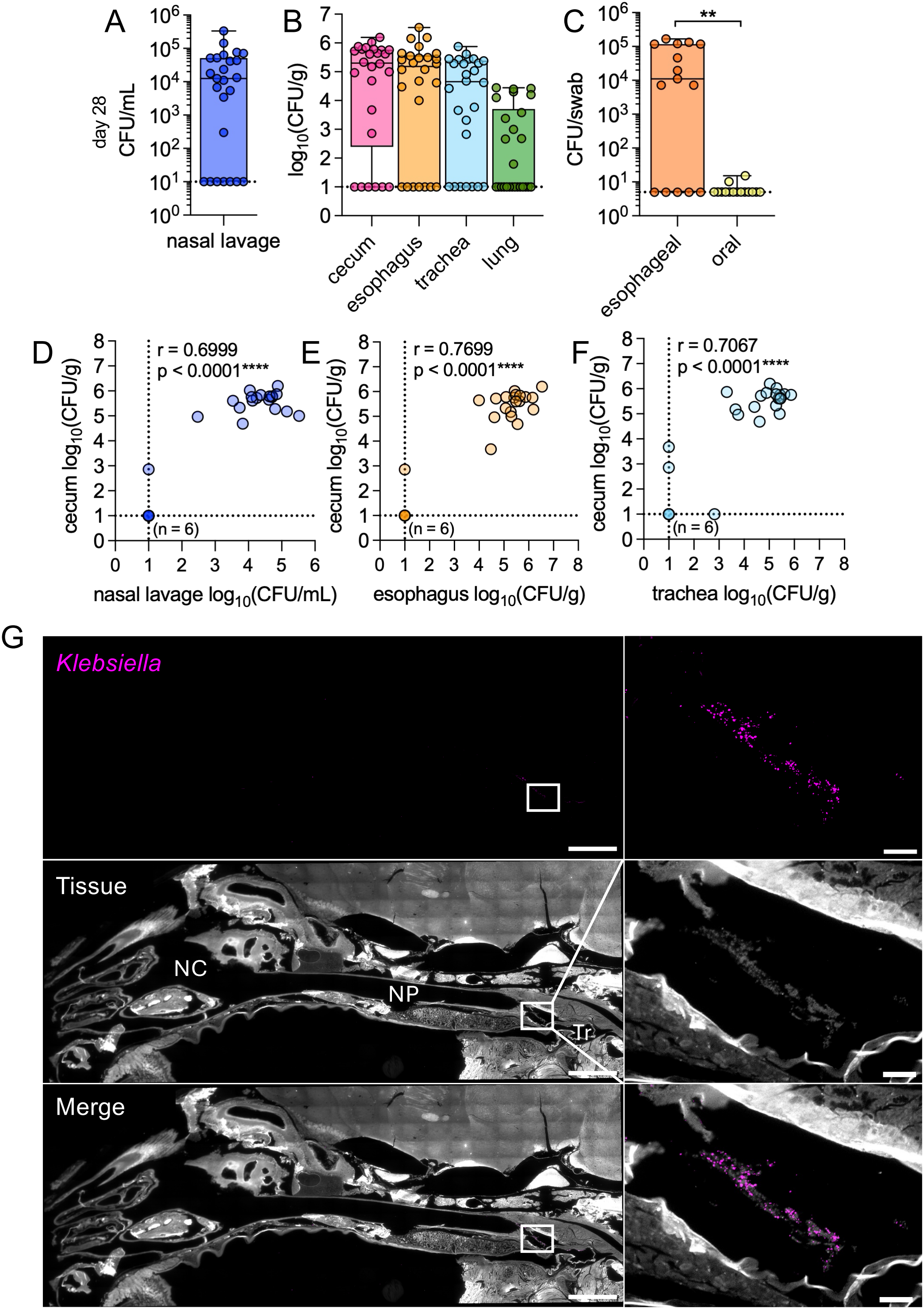
*Klebsiella* colonizes the nasal cavity, esophagus, and trachea following oral pipette feeding. Mice were infected with *Klebsiella* by oral pipette feeding in 50µL x 2 doses. *Klebsiella* burdens in (A) nasal lavage or (B) indicated organs at day 28 post-infection. Each symbol represents one mouse (n=26). Pooled data from four independent experiments. Number of points on limit of detection: nasal lavage (7), cecum (6), esophagus (7), trachea (8), lung (13). (C) *Klebsiella* burdens from swabs of esophagus/pharynx or oral cavity at day 28 post-infection. Each symbol represents one mouse (n=15). Pooled data from two independent experiments. Number of points on limit of detection: pharynx/esophagus (5), oral (13). (D-F) Correlation plots of *Klebsiella* burdens in indicated organ vs cecum. Same data as (A-B). (G) Immunofluorescence microscopy of *Klebsiella* in head sections at day 14 post-infection. NC: nasal cavity; NP; nasopharynx; Tr: trachea. Scale bar indicates 500 microns (left) or 100 microns (right). Representative image from two independent experiments. In (A-C), boxes represent 25^th^ to 75^th^ percentile with middle line at median. Whiskers represent minimum and maximum values. Statistical analyses by (C) Wilcoxon matched-pairs test and (D-F) Spearman correlation. \**p*<0.05, \*\**p*<0.01, \*\*\**p*<0.001, \*\*\*\**p*<0.0001.

Interestingly, Kp also persistently infected the middle ear, causing otitis media. At 14 days post-infection, the airspace was full of bacteria and infiltrating immune cells, accompanied by thickening of the surrounding epithelium (Supplemental Fig. 1A-B). Among mice robustly colonized in the cecum and nose, otitis media was bilaterial in 75% and unilateral in 25% of animals (Supplemental Fig. 1C-E).

Colonization of the middle ears by Kp raised the possibility that nasal lavage collects bacteria from the middle ears in addition to the nasal cavity, since this site is connected to the nasopharynx by the Eustachian tubes. The middle ear bullae are located caudal to the starting point of the nasal lavage at the nasopharyngeal opening (Supplemental Fig. 1F), making it unlikely that the lavage samples this site. To confirm this, we placed trypan blue into the middle ear bullae, then performed a nasal lavage and assessed dye presence. Less than 3% of the placed dye was found in the nasal lavage, near the limit of detection of the assay (Supplemental Fig. 1G), indicating that the bacteria collected by nasal lavage are predominantly sampled from the nasal cavity. Overall, these findings reveal new sites in the upper GI tract and airway that are chronically colonized by Kp and could promote subsequent colonization of the intestinal reservoir.

### Established *Klebsiella* populations in the nose and gut are highly related

Next, we sought to define Kp population dynamics between the nasal cavity, airway, and GI tract across time. We previously assessed Kp dissemination from the lung to the bloodstream using a barcoded KPPR1 library leveraging the STAMPR pipeline^29^. Using this approach, we can track the colonization dynamics of an otherwise isogenic Kp population consisting of ∼40,000 unique clones distinguishable by 25-nucleotide barcodes inserted at the chromosomal Tn*7* site^30^, facilitating quantification of barcode frequencies using DNA sequencing. To investigate Kp colonization dynamics following oral inoculation, we assessed barcode frequencies in singly housed mice inoculated by pipette feeding with 1×10^6^ CFU of the KPPR1-STAMPR barcode library. At 4 hours post-inoculation, the number of unique founders (N_s_) in the nose was about 100-fold lower than in the cecum or colon, indicating a stringent bottleneck restricting access to the nose. These data support the model that only a fraction of the inoculum enters the nasal cavity during pipette feeding while the majority of bacteria are swallowed into the GI tract. At later timepoints, the number of unique clones sharply declined at all three sites until 1 to 11 unique founders gave rise to the populations found at 14 days post-inoculation (Fig. 2A-C). In contrast to the declining number of founders, the total CFU burdens increased or remained stable across time, indicating that these few founders expand to establish persistent populations in the nasal cavity and intestine (Supplemental Fig. 2A-C).

**Figure 2.**
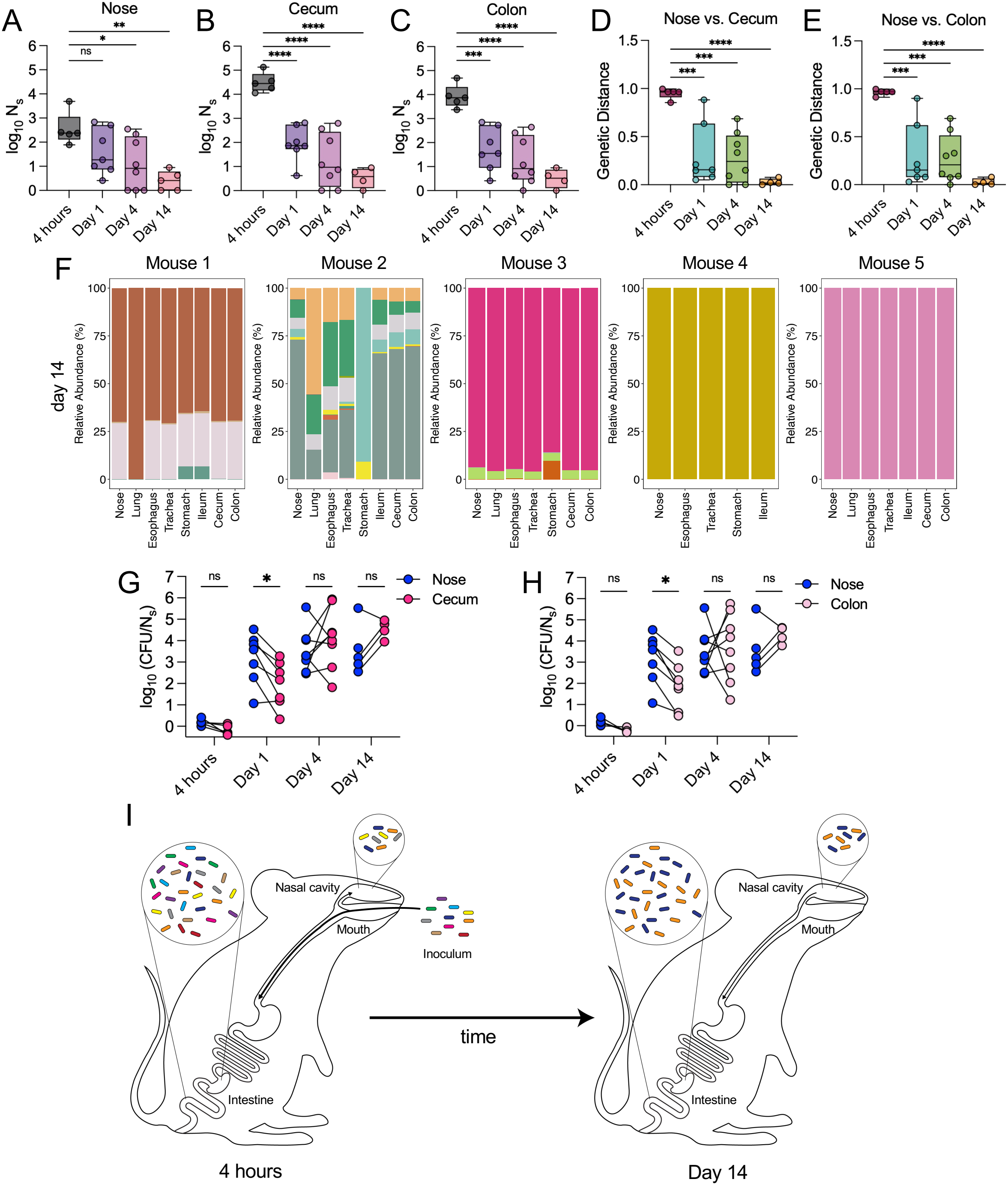
Established *Klebsiella* populations in the nose and gut are highly related. Mice were infected with KPPR1-STAMPR by oral pipette feeding in 50µL x 2 doses. Number of unique founders (N_s_) in (A) nasal lavage (B) cecum or (C) colon. (D-E) Genetic distance between indicated comparisons. (F) Relative abundances of individual genetic barcodes at day 14 post-infection. Each color represents a distinct barcode. Samples with undetectable CFU are not shown. (G-H) CFU/N_s_ for nasal lavage and indicated organ. Lines connect samples from the same mouse. (I) Model of Kp population dynamics of nasal and intestinal colonization following oral pipette feeding. In (A-E), boxes represent 25^th^ to 75^th^ percentile with middle line at median. Whiskers represent minimum and maximum values. All data pooled from three independent experiments. Each symbol represents one mouse (n=4-8). Statistical analyses by (A-E) one way-ANOVA with Dunnett’s test or (G-H) paired t tests with Holm-Sidak test. \**p*<0.05, \*\**p*<0.01, \*\*\**p*<0.001, \*\*\*\**p*<0.0001, NS = not significant.

In other sites in the GI tract and airway at 4 hours post-inoculation, CFU burdens and the number of founders were low, with many mice having no detectable CFU in these tissues. At day 1 and 4, bacterial burdens and founder numbers were stable in the majority of animals. By day 14, the number of founders became limited to 1 to 11, similar to the nose and gut, while CFU burdens increased or remained stable (Supplemental Fig. 2D-M). Taken together, these data indicate that most of the bacterial clones present in the airway and GI tract are cleared from the host, but a small number of clones establishes prolonged colonization.

The overlap and small numbers of founder clones in the nose, cecum, and colon at 14 days post-inoculation led us to hypothesize that they represent very similar populations. We therefore compared the relatedness between these populations using genetic distance. In this metric, low values indicate high barcode similarity between two populations and high values indicate low similarity. At 4 hours post-inoculation, the genetic distance between the nose vs. cecum or nose vs. colon were near the maximum limit, indicating highly distinct populations early following inoculation. Remarkably, genetic distance declined over time until the populations became nearly identical by day 14 (Fig. 2D-E). At this time, the Kp populations isolated from different sites in individual mice had highly similar genetic identities, often dominated by a single clone (Fig. 2F). Comparisons of populations in the nose to the trachea, esophagus, and ileum revealed a similar pattern where genetic distance decreased over time (Supplemental Fig. 2N-P). These observations were reflected in the frequencies of individual barcodes in these sites (Supplemental Fig. 3A-C). Overall, these data show that established Kp populations in the nasal cavity and intestine are highly similar and contain very few unique founders that converge over time.

Finally, we quantified the expansion of founders by dividing the total CFU by the number of unique founders (CFU/N_s_). At day 1 post-inoculation, bacterial expansion was higher in the nose compared to the cecum or colon. At later timepoints, replication in the large intestine caught up to nasal bacterial expansion (Fig. 2G-H, Supplemental Fig. 3D-F). Since the nasal cavity is upstream of the intestinal tract with its contents being constantly swallowed, these data support the model that early replication in the nose is followed by bacterial transit and replication within the intestine. Interestingly, the two mice at day 1 post-inoculation with the highest genetic distance and therefore least similarity between the Kp populations in the nose and colon also had the lowest replication at these sites, further corroborating the idea that replication in the nose drives intestinal colonization.

Taken together, our data support a model that following oral pipette feeding, a fraction of the Kp inoculum colonizes the nasal cavity while the majority of the inoculum transits through the intestinal tract. Over time, the nasal population replicates and expands, then transits into the GI tract where further bacterial replication occurs to subsequently establish the intestinal reservoir (Fig. 2I).

### Bypassing nasal colonization reduces *Klebsiella* intestinal carriage

We next tested if Kp nasal colonization is necessary for the establishment of intestinal carriage. During pipette feeding, two doses of 50μL are administered, completely filling the oral cavity. We reasoned that this large volume facilitates the uptake of a fraction of the inoculum into the nasal cavity through the nasopharyngeal opening. We therefore administered the same dose of Kp within a smaller volume to reduce the likelihood of nasal inoculation, which successfully bypassed nasal colonization (Fig. 3A). Importantly, colonization of the cecum and esophagus were also reduced in mice inoculated with a smaller volume, suggesting that nasal colonization enhances the establishment of the intestinal reservoir. However, in the small-volume group, two mice had no detectable Kp in the nasal cavity yet showed colonization of the cecum and esophagus at day 14, suggesting either that nasal colonization is not strictly required for intestinal colonization or that clearance of nasal Kp can occur after gut carriage is established (Fig. 3B). Kp burdens in feces and esophageal swabs were also lower in mice fed with a small volume (Fig. 3C-D). Mice in the 50μL x2 group showed transient loss of less than 10% body weight, indicating low morbidity during persistent Kp colonization (Supplemental Fig. 4A). Together, these data suggest that Kp colonization of the nasal cavity promotes the pathogen’s ability to establish a niche in the intestine.

**Figure 3.**
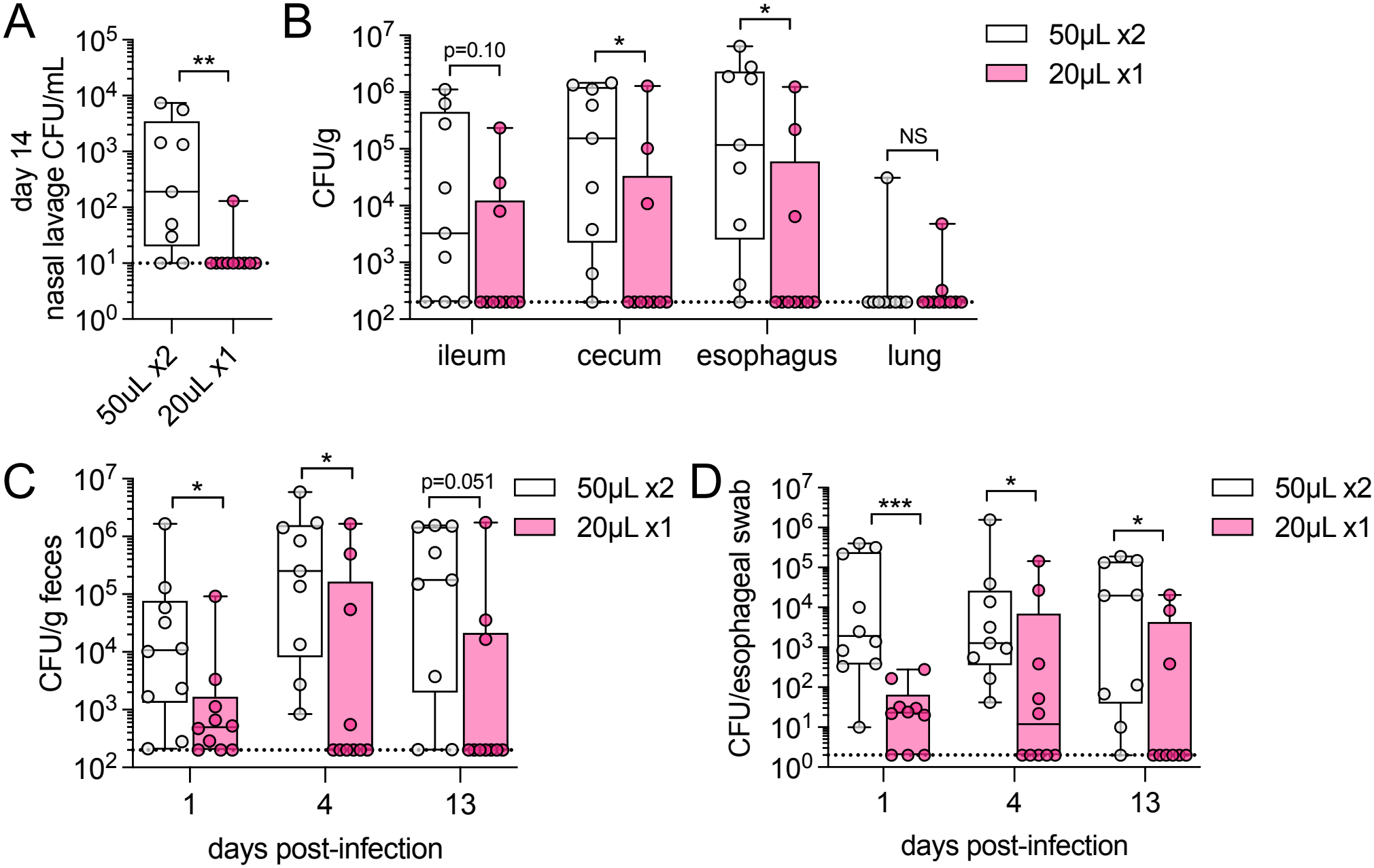
Bypassing nasal colonization reduces *Klebsiella* intestinal carriage. Mice were infected with 1x10^6^ CFU *Klebsiella* by oral pipette feeding in 50µL x 2 or 20µL x 1 doses. *Klebsiella* burdens in (A) nasal lavage or (B) indicated organs at day 14 post-infection. *Klebsiella* burdens in (C) feces or (D) esophageal swabs. Each symbol represents one mouse (n=9-10). Pooled data from two independent experiments. Boxes represent 25^th^ to 75^th^ percentile with middle line at median. Whiskers represent minimum and maximum values. Statistical analyses by Mann-Whitney test. \**p*<0.05, \*\**p*<0.01, \*\*\**p*<0.001, \*\*\*\**p*<0.0001, NS = not significant.

### Large volume intranasal inoculation of *Klebsiella* facilitates intestinal carriage

Following our observation that bypassing Kp nasal colonization during oral inoculation reduces intestinal carriage, we hypothesized that nasal colonization is sufficient to initiate gut colonization. We tested this by directly administering Kp intranasally. Consistent with published studies^31^, in the majority of mice inoculated by oral gavage or intranasally with a small volume (5μL), Kp was cleared from the nose and intestine by day 14. In contrast, large-volume (75μL) intranasal inoculation with the same bacterial dose established persistent colonization of the nasal passages as well as robust intestinal and esophageal colonization at similar levels to oral feeding (Fig. 4A-D). Mice inoculated intranasally with a large volume experienced less than 10% weight loss that was recovered by day 7 and minimal mortality over two weeks, indicating low morbidity during sustained nasal and intestinal colonization (Supplemental Fig. 4B-C).

**Figure 4.**
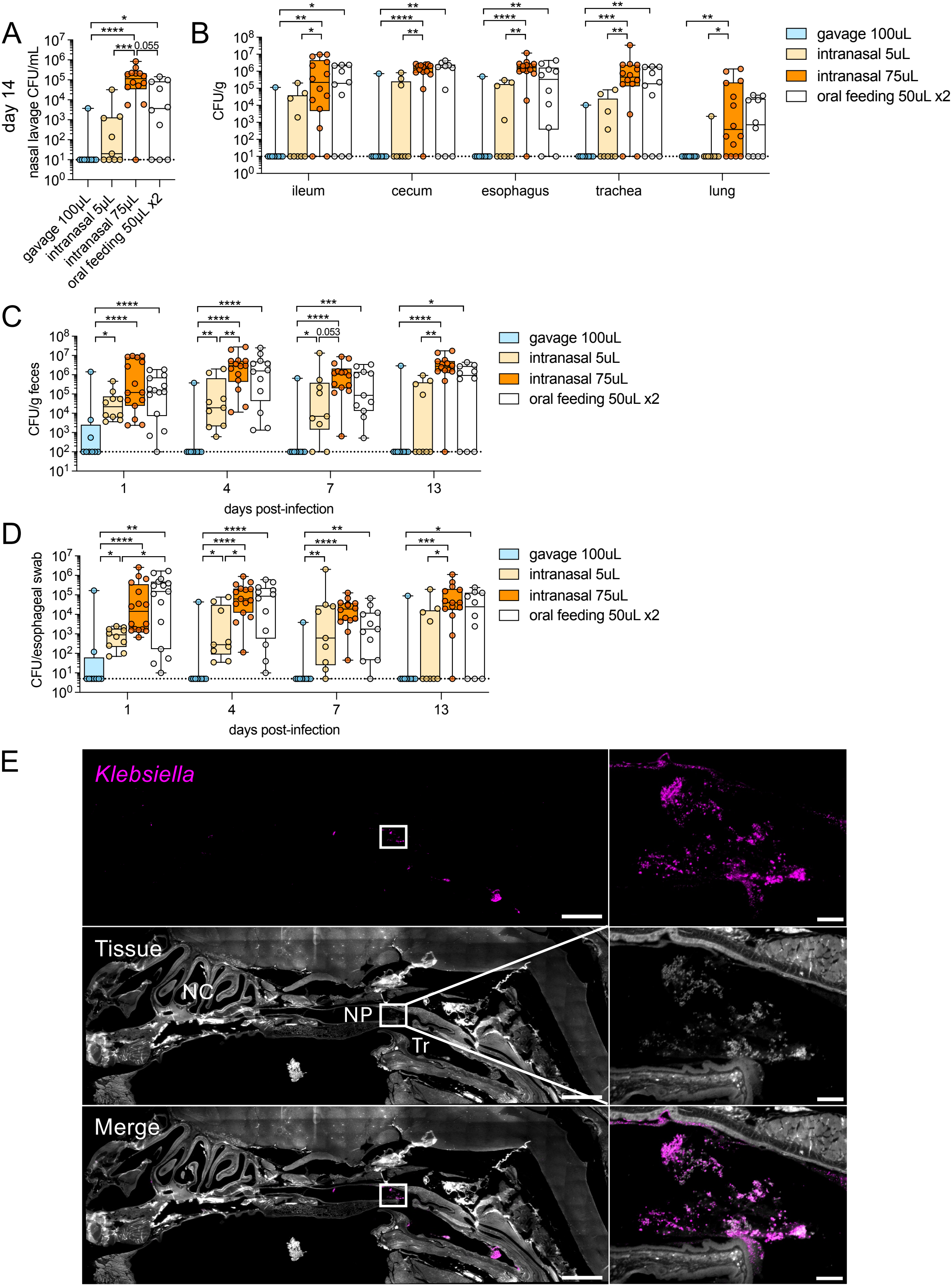
Large volume intranasal inoculation of *Klebsiella* facilitates intestinal carriage. Mice were infected with *Klebsiella* by indicated method. *Klebsiella* burdens in (A) nasal lavage or (B) indicated organs at day 14 post-infection. *Klebsiella* burdens in (C) feces or (D) esophageal swabs. Each symbol represents one mouse (n=9-15). Pooled data from three independent experiments. (E) Immunofluorescence microscopy of *Klebsiella* in head sections at day 14 post-infection. NC: nasal cavity; NP; nasopharynx; L: larynx; Tr: trachea. Scale bar indicates 500 microns (left) or 100 microns (right). Representative image from two independent experiments. In (A-D), boxes represent 25^th^ to 75^th^ percentile with middle line at median. Whiskers represent minimum and maximum values. Statistical analyses by one-way ANOVA with Tukey’s test. \**p*<0.05, \*\**p*<0.01, \*\*\**p*<0.001, \*\*\*\**p*<0.0001, NS = not significant. All unmarked pairwise comparisons are not significant.

Kp colonization of the intestine following intranasal inoculation required large-volume delivery, suggesting that Kp colonizes a distal part of the nasal passages following intranasal delivery. We confirmed this using immunofluorescence microscopy, revealing Kp as large aggregates in the distal nasopharynx and coating the epithelium (Fig. 4E). Kp also colonized the larynx and trachea but rarely the turbinates of the nasal cavity, similar to mice inoculated by oral pipette feeding (Fig. 1G). Only minimal to mild inflammation of the nasal cavity, nasopharynx, and larynx was observed in animals infected with Kp via large-volume intranasal or oral inoculation (Supplemental Fig. 4D-E), indicating non-inflammatory pathogen carriage in the nasal passages. Altogether, these data show that Kp colonization of the distal nasopharynx promotes subsequent intestinal colonization.

### *Klebsiella* capsule is required for persistent nasal colonization

Several virulence factors support Kp pathogenesis in the lung, blood, and gut^25,32–35^. Among these, bacterial capsule is critical for protection from the host immune response^22–24,36–38^. Following oral feeding, a capsule-null Kp mutant, *ΔwcaJ*, was defective in persistent colonization of the nasal cavity, esophagus, and trachea. Capsule-deficient Kp was also defective in intestinal colonization, in line with published work^24^ (Fig. 5A-D). In competition experiments, capsule-deficient Kp was outcompeted by wild-type bacteria across the airway, including the nasal cavity, and GI tract (Fig. 5E-G). Thus, bacterial capsule plays a key role in supporting Kp colonization of the nasal cavity in addition to other airway niches and the GI tract.

**Figure 5.**
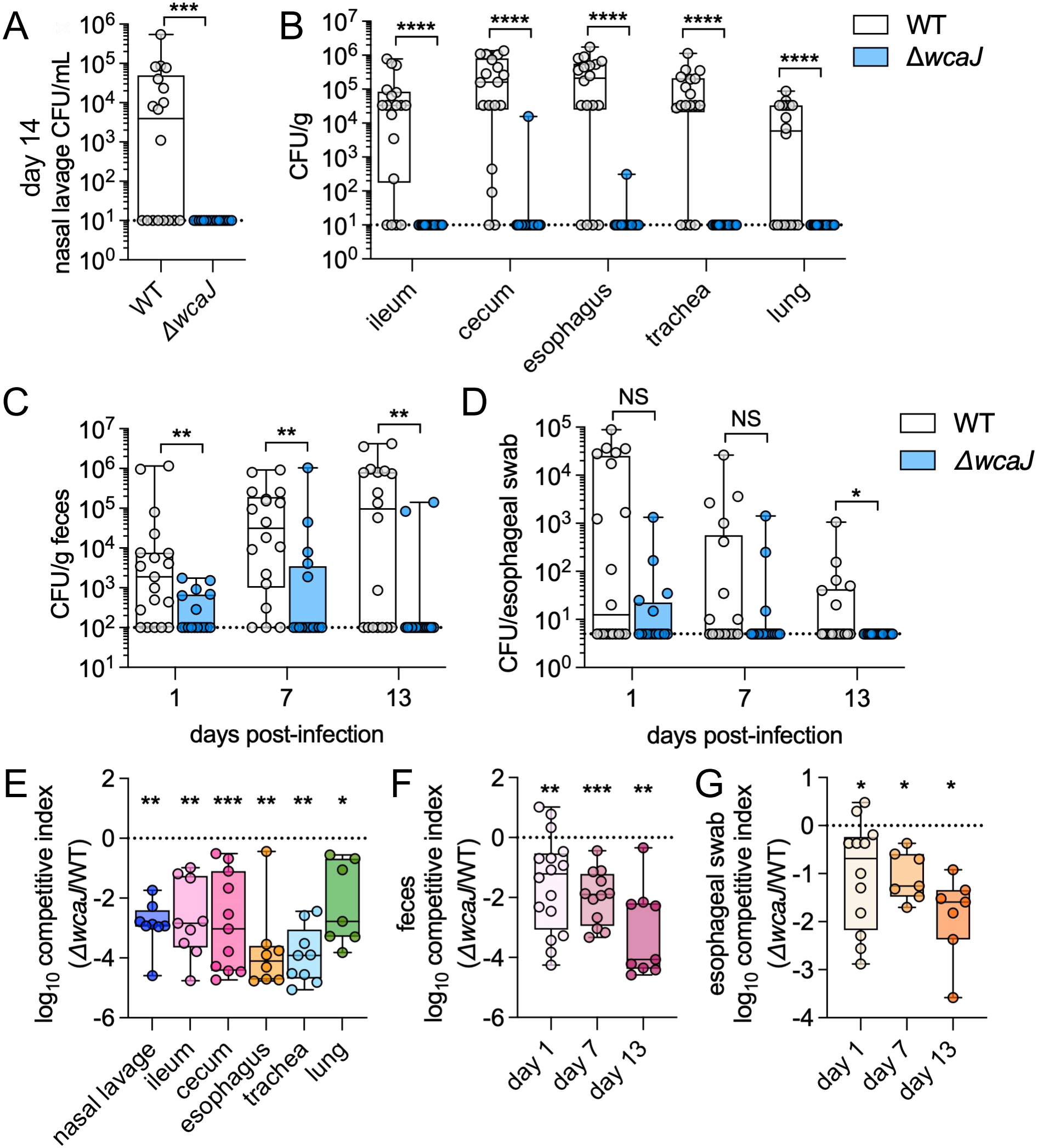
*Klebsiella* capsule is required for persistent nasal colonization. (A-D) Mice were infected with either WT or capsule-deficient *ΔwcaJ* strain by oral pipette feeding in 50µL x 2 doses. *Klebsiella* burdens in (A) nasal lavage or (B) indicated organs at day 14 post-infection. *Klebsiella* burdens in (C) feces or (D) esophageal swabs. Each symbol represents one mouse (n=9-15). Pooled data from three independent experiments. (E-G) Mice were infected with 1:1 mix of WT and *ΔwcaJ* strains by oral pipette feeding in 50µL x 2 doses. Competitive index in (E) indicated organs at day 14 post-infection or at indicated timepoints in (F) feces or (G) esophageal swabs. Each symbol represents one mouse (n=7-16). Samples with undetectable CFUs of both strains are not shown. Pooled data from two independent experiments. Boxes represent 25^th^ to 75^th^ percentile with middle line at median. Whiskers represent minimum and maximum values. Statistical analyses by (A-D) Mann-Whitney test or (E-G) Wilcoxon signed rank test. \**p*<0.05, \*\**p*<0.01, \*\*\**p*<0.001, \*\*\*\**p*<0.0001, NS = not significant.

### Non-hypervirulent *Klebsiella* and extraintestinal pathogenic E. coli do not persistently colonize the nasal cavity

Kp strains are broadly categorized as “hypervirulent” or “classical” depending on the presence of virulence factors underlying distinct clinical manifestations^39,40^. Since our findings focus on the hypervirulent strain KPPR1, we wondered whether classical Kp also persistently colonizes the nasal cavity and gastrointestinal tract following oral pipette feeding. We tested NJST258_2, a carbapenem-resistant strain in the globally widespread sequence type 258^41^. Even at a high inoculum of 5x10^8^ CFU, NJST258_2 was largely undetected in the nasal cavity at day 14 post-infection (Supplemental Fig. 5A). NJST258_2 colonized the esophagus at low burdens in a few animals (3/12), and only about half of animals (7/12) sustained low levels of colonization in the cecum (Supplemental Fig. 5B).

We also tested whether nasal colonization occurs with a closely related pathogen, *Escherichia coli* JJ2528, a clinical isolate which similarly leverages the intestine as a major reservoir preceding invasive infection^42^. Similar to Kp NJST258_2, even at a high dose of 1x10^8^ CFU, *E. coli* JJ2528 did not persistently colonize the nasal cavity. Only a few mice were colonized in the esophagus (2/28), and cecal colonization was detected at low burdens in about half of the animals (15/28) (Supplemental Fig. 5C-D). Altogether, these data show that hypervirulent Kp exhibits an enhanced ability to persist in the nasal cavity and GI tract, highlighting strain-specific adaptations that allow host colonization of diverse body sites.

## Discussion

The intestine is a major reservoir for asymptomatic Kp colonization that serves as a source for disseminated infection, reflected in the high concordance of strains found in the gut compared to sites of invasive disease^6,7^. Our study highlights the nasal cavity as an overlooked site of Kp colonization that promotes subsequent intestinal carriage. We hypothesize that the major mechanism by which oral pipette feeding of mice leads to long-term intestinal colonization is by establishing a reservoir in the distal nasopharynx that subsequently seeds the GI tract. Building on published work reporting gut and oropharyngeal colonization following pipette feeding^24^, we find that Kp establishes robust colonization of the nasal cavity, esophagus, and trachea for multiple weeks. Our findings are also in line with published work showing that other Kp strains delivered orally under isoflurane anesthesia establish transient nasal and persistent gut colonization^43^. We find that bypassing nasal colonization by feeding in a small volume attenuates gut carriage, further supporting the role of nasal colonization in promoting establishment of the gut reservoir. Large-volume intranasal inoculation is sufficient to induce long-term intestinal colonization, consistent with intranasal delivery of an avirulent Kp strain in outbred mice leading to gut colonization^44^. Overall, our work ties together several observations in the field validating that nasal colonization supports the establishment of Kp gut carriage.

Our findings uncover specific body sites that sustain chronic Kp colonization. At 14 days post-infection, Kp was found in the distal nasopharynx and trachea but rarely the nasal turbinates. Kp colonized the esophagus but not the oral cavity, consistent with a model of bacterial translocation from the nasopharynx through the larynx into the esophagus and intestine. Kp also persistently colonized the middle ear, which was surprising since Kp infection of the human ear is rare^45,46^. Future studies will investigate the molecular mechanisms that promote Kp colonization of specific body sites including the nasopharynx.

Additionally, our studies tracking barcoded bacteria shed light on the colonization dynamics of Kp in the gut and airway. At 4 hours following oral delivery, the majority of barcodes transited into the large intestine while only a fraction of the total pool was found in nasal cavity, consistent with a very small portion of the inoculum entering the nasopharynx during feeding. Over the next few days, the number of barcodes sharply decreased as only a small number of founders established long-term colonization, likely constrained by the host immune system, competition with the resident microbiota, and limitation of space and resources. By day 14, fewer than a dozen founders were identified throughout the airway and GI tract, with highly similar populations in the nose and gut (see model in Fig. 2I). The nose is upstream of both the GI tract and airway with nasal contents constantly being swallowed into the gut^17^, positioning bacteria in the nasal cavity to subsequently colonize multiple tissue sites. Taken together, these data support the hypothesis that Kp first establishes colonization of the nose, replicates in this niche, then transits into the GI tract to subsequently establish an intestinal reservoir.

Our findings offer new insights into technical considerations of Kp airway infection in murine models. While intranasal inoculation under anesthesia is widely used to study pneumonia in mice, acute mortality limits the ability to examine chronic, asymptomatic nasal colonization as seen in humans^37,47–49^. On the other hand, small-volume intranasal inoculation led to transient nasal colonization, consistent with published work^31^. Building on these models, we report that large-volume intranasal inoculation without anesthesia establishes nasal colonization of hypervirulent Kp for multiple weeks without significant morbidity, providing a platform to study chronic nasal, lung, and intestinal colonization. Future work will leverage this model to investigate host response and bacterial adaptations during Kp persistence in the airway.

Finally, bacterial capsule was critical for nasal colonization, consistent with previous findings in the intestine, bloodstream, and lung^22–24,36–38^. Other bacterial factors likely also contribute to colonization of the nasal mucosa and evasion of the local host immune response, which will be illuminated by further studies. Additionally, future work will investigate if nasal colonization primes Kp for intestinal carriage by triggering the expression of bacterial factors that enhance gut colonization. Other pathogens such as *Vibrio cholerae* and *Citrobacter rodentium* undergo similar priming, reflected in the “hyperinfectivity” of bacteria shed in feces showing enhanced transmission compared to bacteria grown in pure culture^50–52^. In human stool, *V. cholerae* transcriptionally upregulates a range of genes facilitating nutrient uptake while downregulating those involved in chemotaxis^50^; whether *Klebsiella* undergoes transcriptional reprogramming in the nasopharynx will be a future focus of study.

Our study contains limitations that require investigation to better define nasal Kp colonization. Since Kp is nasally carried in 1-20% of humans^8–12^, our findings compel future studies to characterize the human nasal niche and determine its contribution to subsequent gut colonization and disseminating infection in patient populations. Additionally, in our mouse model, coprophagy and fecal contamination of the cage environment could lead intestinal Kp to reseed the nasal cavity and oropharynx. While the anatomical positioning of the nasal cavity upstream of the GI tract supports our model that nasal populations give rise to the intestinal reservoir, additional investigation with interventions to limit contact with feces could clarify the colonization dynamics of Kp.

Several factors contribute to current limitations in our understanding of nasopharyngeal Kp colonization in humans. First, carriage rates are highly variable across global populations. While Kp carriage rates in the nose and throat in developed countries are 5% or lower^9,53,54^, incidence is elevated up to 15% in low/middle income countries and correlates with increased age and poor access to hygiene, suggesting that socioeconomic and environmental factors strongly influence pathogen colonization^8,10–12,55^. Another consideration is anatomical location. Swabs of anterior nares may not sample deep enough into the nasal passages to detect a distal niche, warranting future human studies to use nasopharyngeal swabs for carriage detection. Finally, nasal colonization may be transient in humans. If Kp is cleared from the nasal cavity following an early GI seeding event, longitudinal studies will be critical to uncover whether nasal colonization promotes the establishment of intestinal carriage in humans.

Looking forward, our work underscores the need for future studies on the nasal cavity as a reservoir for *Klebsiella* colonization and its impact on subsequent infection. Recently, the large-scale CARRIAGE study highlighted a distinct subset of nasal microbiomes dominated by Kp^56^, corroborating the idea that Kp robustly colonizes the nasal cavity in certain individuals and raising questions about whether this impacts their risk for gut carriage and subsequent infection. Ultimately, surveillance approaches and decolonization strategies targeting the nasal cavity may effectively reduce Kp infections in high risk populations, building on routine nasal screening for other pathogens such as *Staphylococcus aureus*^57^ and small-scale studies using nasal sprays to eliminate Kp in intensive care patients^58^. Overall, findings from this work will support future investigation of the nasal cavity as a reservoir for Kp and inform interventions to mitigate infections with multidrug-resistant pathogens.

## Methods

### Mice

C57BL/6J mice were obtained from the Jackson Laboratory and maintained at Baylor College of Medicine. Mice of either sex between 7-12 weeks of age were used for all experiments. All animal studies were performed in strict accordance with Baylor College of Medicine Institutional Animal Care and Use Committee-approved protocols (protocol AN-6675). Mice were typically housed at 4 per cage. For certain experiments, mice were singly housed (STAMPR experiments; Figure 2 and Supplemental Figures 2-3) or housed at 1 to 2 per cage (Figures 3 & 4, Supplemental Figure 4) to minimize microbial transfer between animals.

### Bacteria

Wild-type Kp (KPPR1S, streptomycin-resistant derivative of KPPR1)^59^, the isogenic *ΔwcaJ* mutant^60^, KPPR1-STAMPR^30^, NJST258_2^41^, and *E. coli* JJ2528^42^ were previously described.

### Mouse Infections

Kp was cultured to stationary phase at 37°C and 250 rpm shaking for 16 hours in LB broth supplemented with 500 μg/mL streptomycin (Sigma). For oral pipette feeding, mice were fasted of food and water for 2 to 4 hours and subsequently inoculated with 1×10^6^ colony-forming units (CFU) Kp total in 2 doses of 50 μL 2% sucrose in phosphate-buffered saline (PBS), as previously described^24^. For intranasal inoculation, mice were restrained in the supine position without anesthesia using a modified 50 mL conical tube with the tip removed. 2×10^6^ CFU Kp total was administered in 5 μL or 75 μL PBS, half of the total volume per nare.

For competitive infections, WT and *ΔwcaJ* mutant marked with antibiotic selection were mixed at a 1:1 ratio with 1x10^6^ CFU per strain. Competitive indices were calculated by CFU using the following equation: (mutant output/wild-type output)/(mutant input/wild-type input).

### Sample collection and bacterial CFU quantifications

Nasal lavages were performed as previously described^43^ with the modification that 20 gauge x 38mm plastic feeding tubes (Instech) were used instead of metal needles. 1mL sterile PBS was flushed into the nasopharyngeal opening and collected at the nares (Supplemental Video 1).

Esophagus, trachea, cecum, and stomach were collected as whole organs. Ileum and colon samples were collected as ∼2cm of tissue adjacent to the cecum. Tissues were collected in 1mL sterile PBS, weighed, and homogenized for 40 seconds at 6m/sec with 6.35mm ceramic spheres (MP Biomedicals) using a FastPrep-24 5G bead beater (MP Biomedicals).

Fecal samples were collected into 2mL tubes (VWR) containing 1mL PBS and 5-15 2.7mm soda lime glass beads (Biospec). Cotton-tipped applicators with 3.048mm tip diameter (Puritan) were used for swabs. For the esophagus, the swab was inserted into the back of the throat, then rotated gently ten times. For oral cavity, the inside of both cheeks and tongue were each swabbed gently ten times. For middle ear, the pinnae were removed and the swab was inserted through the auditory canal into the middle ear bullae and rotated gently ten times. Swabs were placed in 2mL tubes containing 500uL PBS. Feces and swabs were shaken at max speed on a tabletop vortex mixer with a tube holder attachment (MoBio) for 1 minute.

Samples were serially diluted ten-fold in PBS, plated on LB agar supplemented with 500 μg/mL streptomycin, and incubated overnight at 30°C. Dilutions of each sample were plated in triplicate.

For experiments measuring dye collection from the middle ear by nasal lavage, the lower jaw and pinnae were removed, then 3uL of 0.4% trypan blue (Gibco) was placed in each middle ear bullae using a micropipette. Nasal lavage was performed as above, samples were centrifuged at 21,000 x g for 10 minutes to remove debris, and OD590 was read in duplicate per sample. A standard curve was generated from 1:1 serial dilutions where the highest standard indicates 6uL of trypan blue mixed with 1mL PBS.

### STAMPR sample preparation and barcode sequencing analysis

Mice were infected with 1×10^6^ CFU KPPR1-STAMPR by oral pipette feeding as above, then the indicated organs were collected at 4 hours, day 1, day 4, and day 14 post-infection. Nasal lavage and organ homogenates (1mL total volume) were prepared as above and plated on 150×15 mm Petri dishes (VWR) containing LB agar with 40 μg/mL kanamycin (Fisher) and incubated overnight at 30°C. Bacteria were collected into PBS and stored at -80°C until further processing. Library preparation, sequencing, and calculation of founding populations (Ns) were performed as previously described^30^. Genetic distance calculations with values ranging from 0 to 1 were performed as previously described^61^.

### Microscopy sample preparation

Whole heads were collected, then skin and lower jaw were removed. Heads were fixed in 10% neutral buffered formalin (VWR) overnight, decalcified in CalEx (Fisher) for 48 hours at room temperature on a rocker, and stored at 4°C in 70% ethanol until further processing. Heads were bisected in the sagittal direction, then tissue pieces were embedded in paraffin and sectioned by standard histological techniques into 4 micron sections. Step sections were taken every 200 microns, five to seven steps per sample.

### Immunofluorescence microscopy

Tissue sections were deparaffinized with xylene (3 washes; 10 minutes each), then rehydrated by washing in decreasing concentrations of ethanol. Antigen retrieval was performed using a tabletop steamer (Elite Gourmet) for 30 minutes in a solution containing 1.2g/L Tris base and 0.37g/L EDTA at pH 8.0. Tissues were permeabilized with 0.5% Triton-X for 20 minutes, then blocked in StartingBlock reagent (ThermoFisher) for 60 minutes. The following antibodies were applied in PBS containing 0.1% bovine serum albumin and 0.1% Tween-20: rabbit anti-*Klebsiella* serum (K1891-20; United States Biologicals) at 1:1000 overnight, followed by AF647-conjugated goat anti-rabbit antibody (Jackson ImmunoResearch 111-605-045) at 1:400 for 60 minutes at room temperature. Samples were washed three times with PBS with 0.1% Tween-20, mounted onto slides in Prolong Glass Antifade Mountant (Thermo Fisher Scientific), and cured for at least 24 hours at room temperature. Images were acquired on a Zeiss Axio Observer Z1 using a Zeiss Fluar 10x objective with a numerical aperture of 0.5 at room temperature with the Zeiss AxioCam MRm camera. Acquisition software was Zen blue 3.2.0.0000. Tissue architecture was imaged as autofluorescence in the green channel. Images were analysed using ImageJ v2.16.0. Adjustments for brightness and contrast were applied to the entire image. No threshold manipulation was performed.

### Histological scoring

Slides were stained with hematoxylin and eosin. Histopathological disease scoring was performed by a blinded board-certified pathologist. Tissue sections were scored on the degree of inflammation on the following scale: 4 – severe, 3 – moderate, 2 – mild, 1 – minimal, 0 – none.

### Statistics

Statistical analyses were performed using Prism v11.0.1 (GraphPad Software). Statistical tests used to compare groups are detailed in figure legends. Statistical significance is denoted as * (*p*<0.05), ** (*p*<0.01), *** (*p*<0.001), **** (*p*<0.0001), or ns (not significant).

## Abbreviations

GI: Gastrointestinal
Kp: Klebsiella *pneumoniae*
KPPR1: Klebsiella *pneumoniae* strain ATCC 43816
Ns: Number of unique founders
STAMPR: Sequence Tag-based Analysis of Microbial Populations with Resampling

## Supplementary information

**Supplemental Figure 1.**
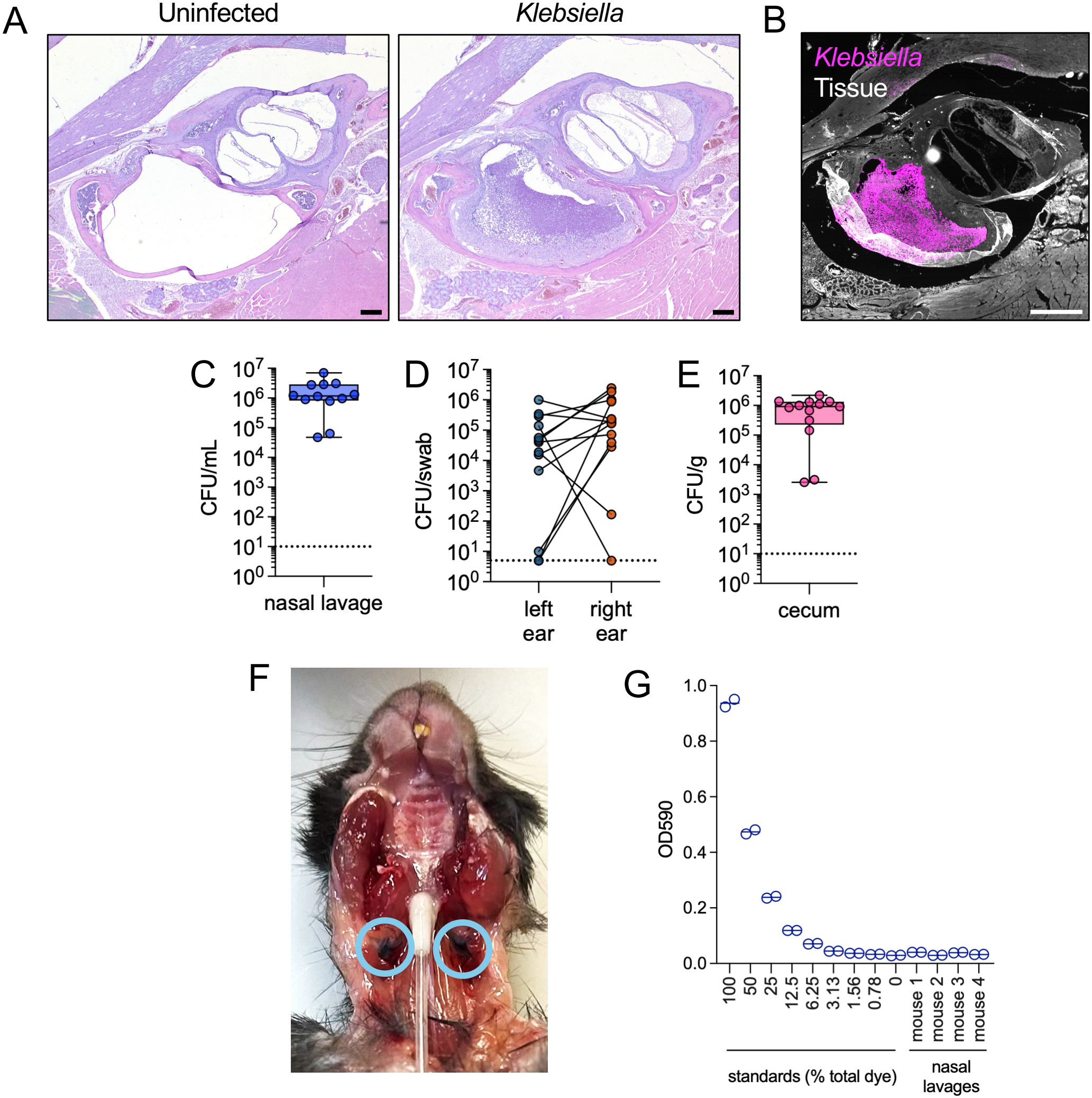
*Klebsiella* persistently colonizes the middle ear cavity. Mice were infected with *Klebsiella* by oral pipette in 50µL x 2 doses. (A) Hematoxylin & eosin stained middle ear sections at day 14 post-infection. Representative image from three experiments. Scale bar indicates 200 microns. (B) Immunofluorescence microscopy of middle ear sections at day 14 post-infection. Representative image from two experiments. Scale bar indicates 200 microns. (C-E) *Klebsiella* burdens in indicated organs. Each symbol represents one mouse (n=12). Pooled data from three independent experiments. Only mice robustly colonized in nose (>10^2^ CFU/mL) are shown. In (C) and (E), boxes represent 25^th^ to 75^th^ percentile with middle line at median. Whiskers represent minimum and maximum values. In (D), lines connect samples from the same mouse. (F) Image showing trypan blue placed in middle ear bullae (blue circles) and starting point of nasal lavage. (G) Optical density of nasal lavages from mice following dye placement in middle ear. Each symbol represents a replicate well of the same sample. Lines represent mean.

**Supplemental Figure 2.**
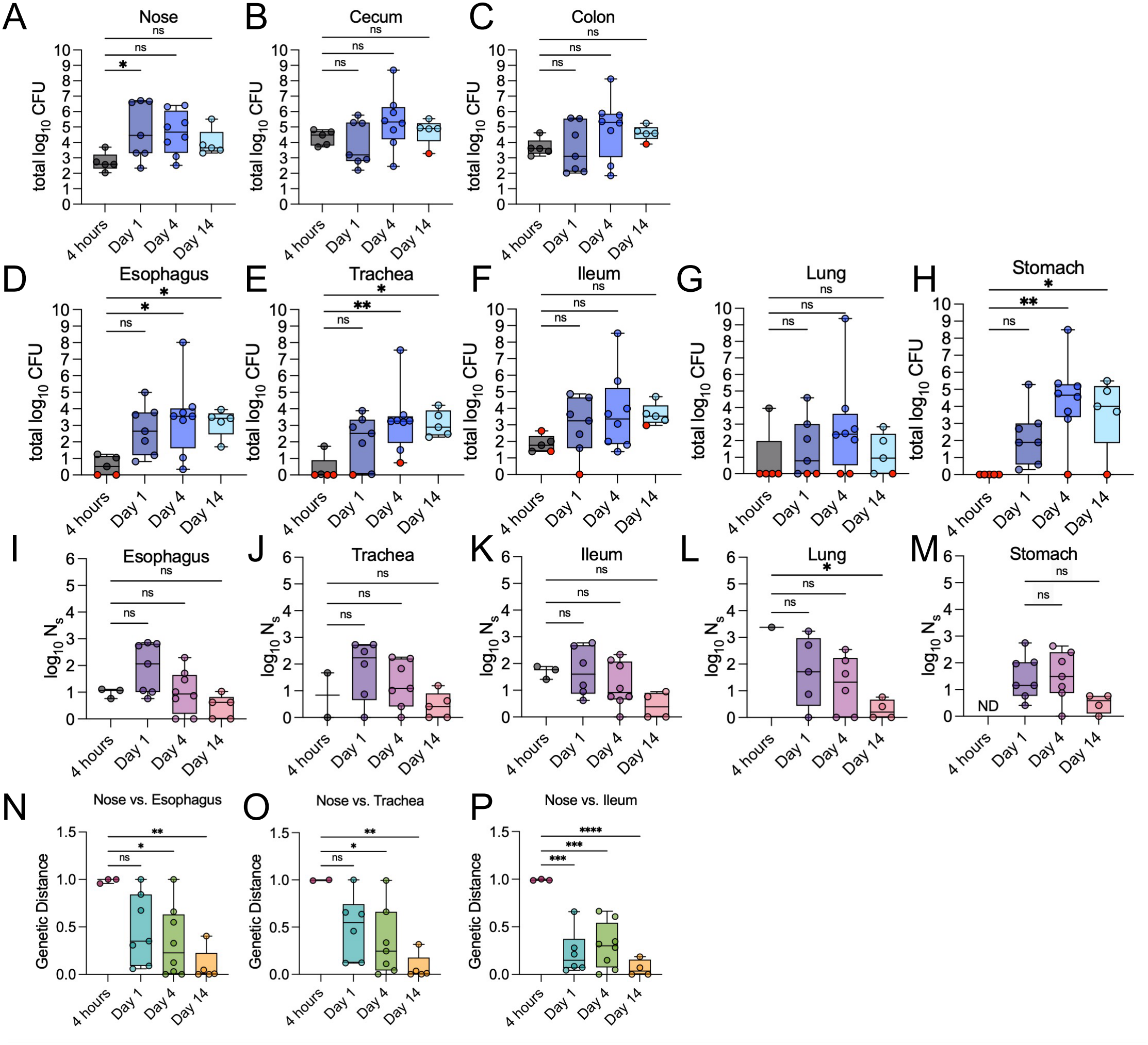
*Klebsiella* colonization dynamics across the gastrointestinal tract and airway. Mice were infected with KPPR1-STAMPR by oral pipette in 50µL x 2 doses. (A-H) *Klebsiella* burdens in indicated organs. Red symbols indicate samples that were unable to be sequenced. (I-M) Number of unique founders (N_s_) in indicated organs. (N-P) Genetic distance between indicated comparison. Boxes represent 25^th^ to 75^th^ percentile with middle line at median. Whiskers represent minimum and maximum values. All data pooled from three independent experiments. Each symbol represents one mouse (n=5-8). All statistical analyses by one way-ANOVA with Dunnett’s test. \**p*<0.05, \*\**p*<0.01, \*\*\**p*<0.001, \*\*\*\**p*<0.0001, NS = not significant, ND = not detected.

**Supplemental Figure 3.**
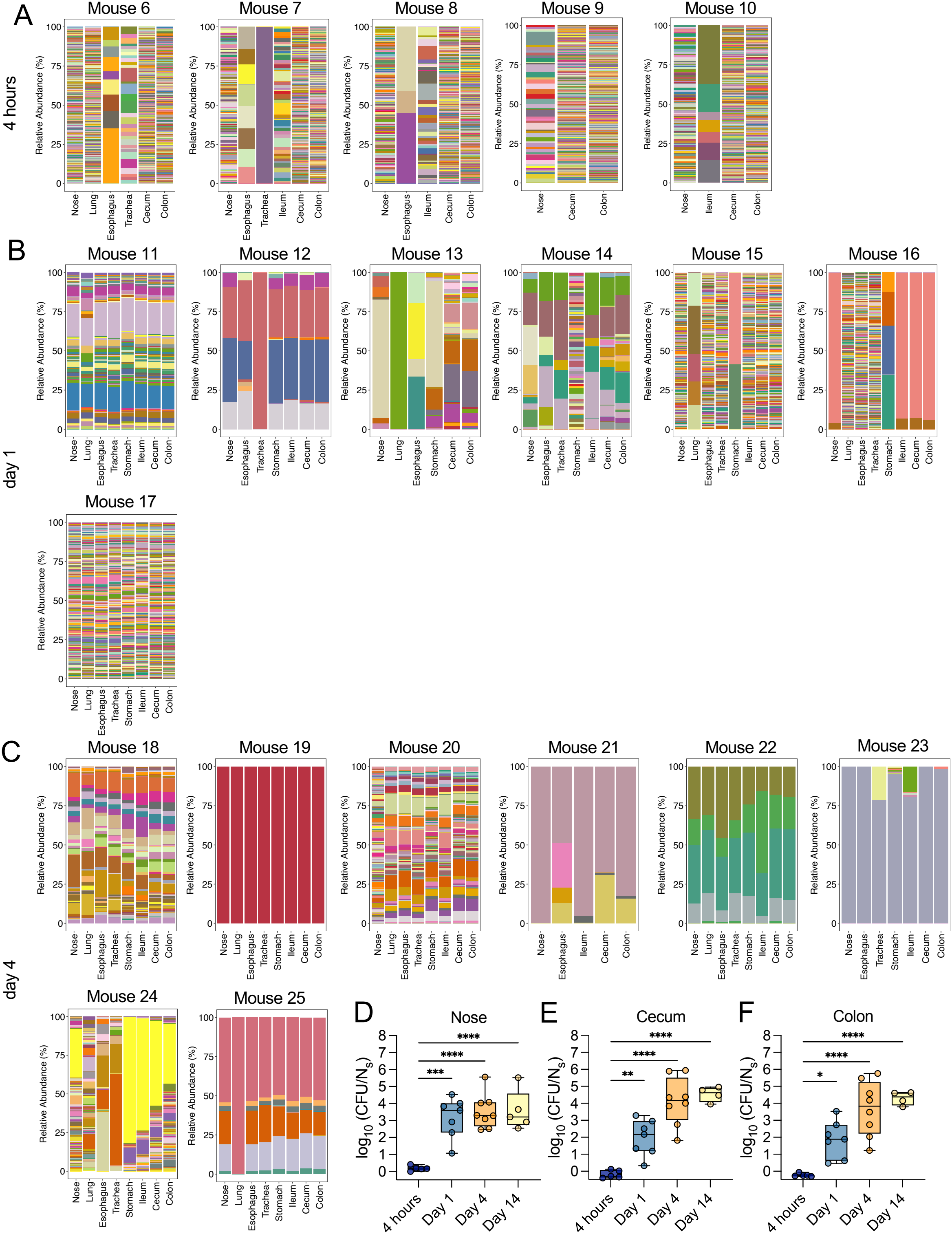
*Klebsiella* spread and expansion through gastrointestinal tract and airway. Mice were infected with KPPR1-STAMPR by oral pipette feeding in 50µL x 2 doses. (A-C) Relative abundances of individual genetic barcodes at indicated timepoint. Each color represents a distinct barcode. Samples with undetectable CFU are not shown. CFU/N_s_ for (D) nasal lavage (E) cecum or (F) colon. Same data as Fig. 2G-H. Boxes represent 25^th^ to 75^th^ percentile with middle line at median. Whiskers represent minimum and maximum values. All data pooled from three independent experiments. Each symbol represents one mouse (n=4-8). Statistical analyses by one way-ANOVA with Dunnett’s test. \**p*<0.05, \*\**p*<0.01, \*\*\**p*<0.001, \*\*\*\**p*<0.0001, NS = not significant.

**Supplemental Figure 4.**
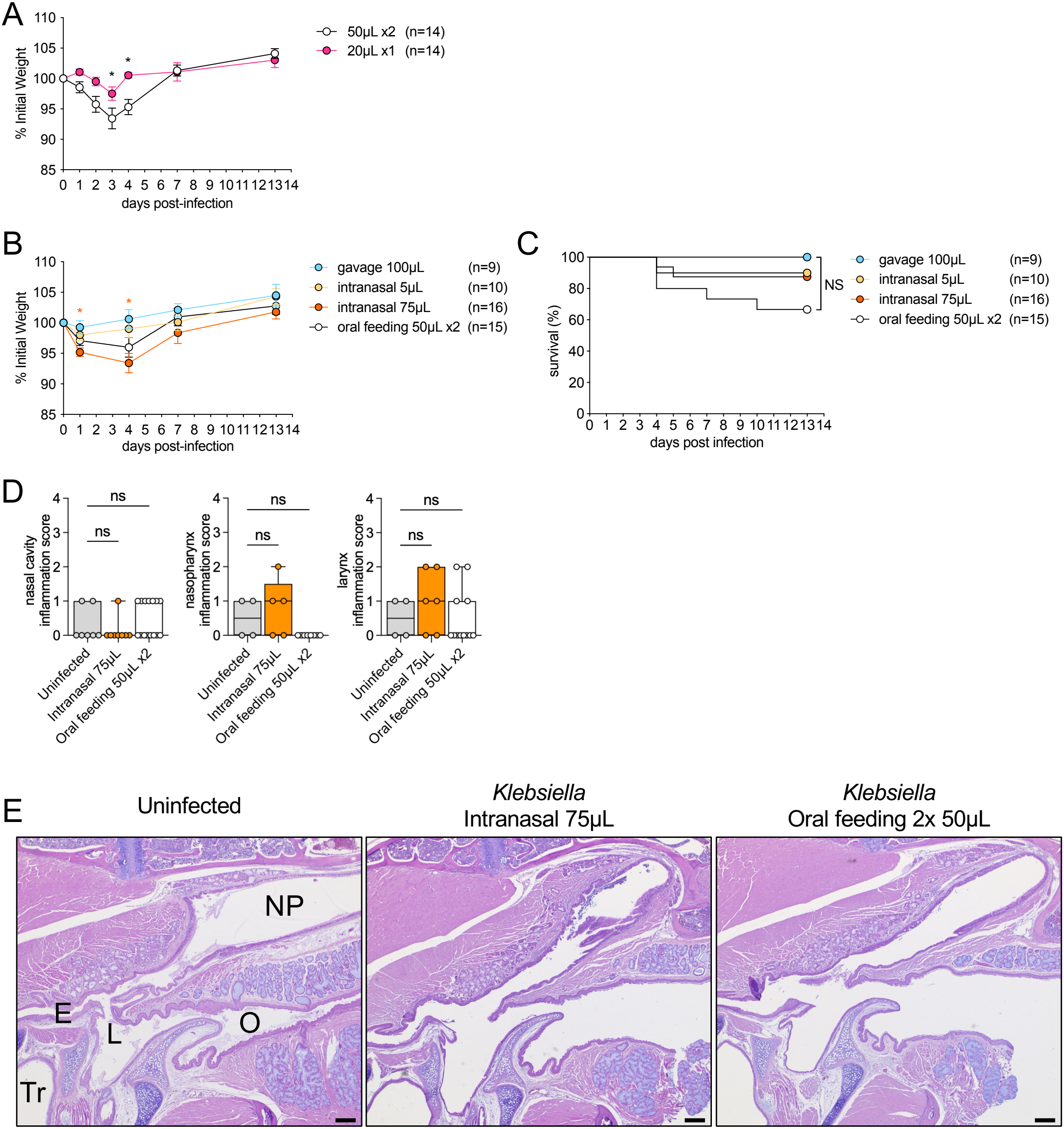
Persistent *Klebsiella* colonization does not cause high morbidity or mortality. Mice were infected with *Klebsiella* by indicated method. (A) Body weight in mice infected with *Klebsiella* in 50µL x 2 or 20µL x 1 dose by oral pipette feeding. Pooled data from two independent experiments. (B) Body weight or (C) survival in mice infected with *Klebsiella* by indicated method. Pooled data from three independent experiments. (D) Histopathological score in indicated site. Pooled data from two to three independent experiments. Scale: 4 – severe, 3 – moderate, 2 – mild, 1 – minimal, 0 – none. (E) hematoxylin & eosin stained tissue sections at day 14 post-infection. Representative images from one to two independent experiments. NP; nasopharynx; O: oral cavity; L: larynx; E: esophagus; Tr: trachea. Scale bar indicates 200 microns. In (A-B), symbols represent mean and bars represent standard error of the mean. In (D), boxes represent 25^th^ to 75^th^ percentile with middle line at median. Whiskers represent minimum and maximum values. Statistical analyses by (A) mixed-effects analysis with Sidak’s test (B) mixed-effects analysis with Tukey’s test (C) Mantel-Cox test with Sidak’s test (D) Kruskal-Wallis test with Dunn’s multiple comparisons. \**p*<0.05, \*\**p*<0.01, \*\*\**p*<0.001, \*\*\*\**p*<0.0001, NS = not significant. In (B), asterisk indicates comparison between gavage 100µL and intranasal 75µL groups. All unmarked pairwise comparisons are not significant.

**Supplemental Figure 5.**
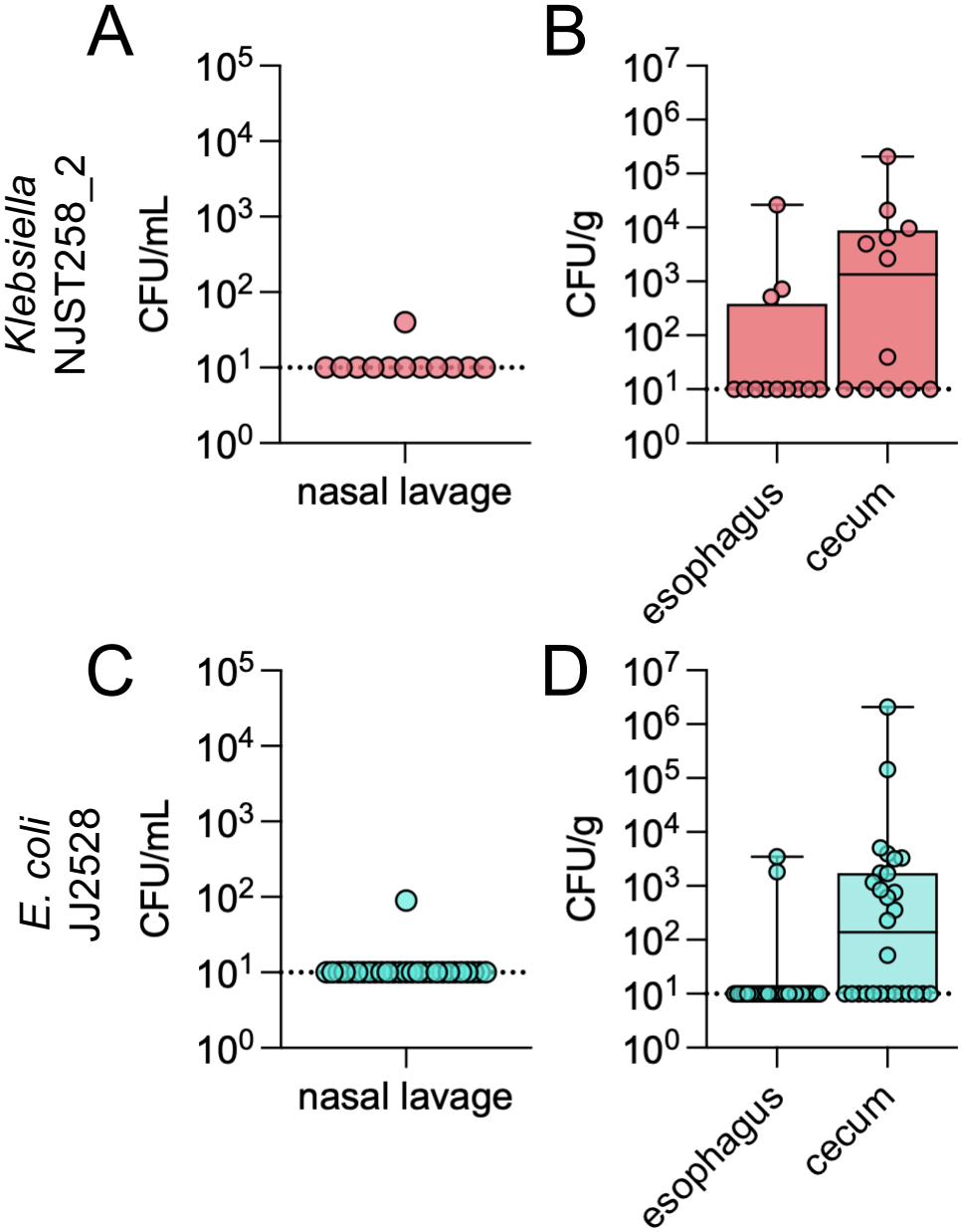
Other *Klebsiella* and *E. coli* strains do not colonize the nasal cavity. (A-B) Mice were infected with 5x10^8^ CFU *Klebsiella* NJST258_2 by oral pipette feeding in 50µL x 2 doses. *Klebsiella* burdens in (A) nasal lavage and (B) cecum or esophagus at day 14 post-infection. Each symbol represents one mouse (n=12). Pooled data from two independent experiments. Number of points on limit of detection: nasal lavage (11), esophagus (9), cecum (5). (C-D) Mice were infected with 1x10^8^ *E. coli* JJ2528 by oral pipette feeding in 50µL x 2 doses. *E. coli* burdens in (C) nasal lavage and (D) cecum or esophagus at day 14 post-infection. Each symbol represents one mouse (n=28). Pooled data from three independent experiments. Number of points on limit of detection: nasal lavage (27), esophagus (26), cecum (13). Boxes represent 25^th^ to 75^th^ percentile with middle line at median. Whiskers represent minimum and maximum values.

**Supplemental Data Table 1.** Extended STAMPR barcoding data.

**Supplemental Video 1**. Nasal lavage procedure.

**Supplemental Code File.**

## Author contributions

RM conceived the study, devised and performed experiments, and analysed data. ASB provided key expertise on the oral feeding model. NM, ACM, NB, and MRK performed experiments. GIB performed library preparation and sequencing for STAMPR studies. BWS performed the histology and histopathological scoring. RAB, KAP, and CLH directed the study. RAB acquired funding. MKW and KH provided key expertise on STAMPR barcoding. RM, CLH, and RAB wrote the original draft. All authors reviewed and edited the manuscript.

## Data availability

Data supporting the findings of this research article are available upon request to the corresponding author.

## Acknowledgements

We thank Ammar Zafar for generously providing the *ΔwcaJ* mutant and KPPR1S parent strain used in this study. We thank the staff at Baylor College of Medicine’s Center for Comparative Medicine for their help in preparing the histological samples and Yupeng Fan for assistance with STAMPR sample collection. This work was supported by NIH Awards R00AI175481 (CLH), U19AI157981 (RAB), and T32DK007664. We thank members of the Britton and Patras labs for scientific discussion. Alexis Wilcox and Elizabeth Madigan assisted with data quality assurance. The authors have no conflicting financial interests.

## Notes

### Competing Interest Statement

The authors have declared no competing interest.

## References

1. Ikuta, K. S. et al. Global mortality associated with 33 bacterial pathogens in 2019: a systematic analysis for the Global Burden of Disease Study 2019. Lancet 400, 2221–2248 (2022).

2. Meatherall, B. L., Gregson, D., Ross, T., Pitout, J. D. D. & Laupland, K. B. Incidence, Risk Factors, and Outcomes of Klebsiella pneumoniae Bacteremia. Am. J. Med. 122, 866–873 (2009).

3. Chen, I. R. et al. Clinical and Microbiological Characteristics of Bacteremic Pneumonia Caused by Klebsiella pneumoniae. Front. Cell. Infect. Microbiol. 12, 903682 (2022).

4. Juan, C. H., Fang, S. Y., Chou, C. H., Tsai, T. Y. & Lin, Y. T. Clinical characteristics of patients with pneumonia caused by Klebsiella pneumoniae in Taiwan and prevalence of antimicrobial-resistant and hypervirulent strains: a retrospective study. Antimicrob. Resist. Infect. Control 9, (2020).

5. Collingwood, A. et al. Epidemiological and Microbiome Associations Between Klebsiella pneumoniae and Vancomycin-Resistant Enterococcus Colonization in Intensive Care Unit Patients. Open Forum Infect. Dis. 7, (2020).

6. Gorrie, C. L. et al. Gastrointestinal Carriage Is a Major Reservoir of Klebsiella pneumoniae Infection in Intensive Care Patients. Clin. Infect. Dis. 65, 208–215 (2017).

7. Martin, R. M. et al. Molecular Epidemiology of Colonizing and Infecting Isolates of Klebsiella pneumoniae. mSphere 1, 261–277 (2016).

8. Martens, L. et al. Nasopharyngeal colonisation dynamics of bacterial pathogens in patients with fever in rural Burkina Faso: an observational study. BMC Infect. Dis. 22, 1–10 (2022).

9. Köck, R. et al. Persistence of nasal colonization with human pathogenic bacteria and associated antimicrobial resistance in the German general population. New Microbes New Infect. 9, 24–34 (2016).

10. Wolf, B. et al. Carriage of gram-negative bacilli in young Brazilian children with community-acquired pneumonia. Int. J. Infect. Dis. 5, 155–159 (2001).

11. Farida, H. et al. Nasopharyngeal Carriage of Klebsiella pneumoniae and Other Gram-Negative Bacilli in Pneumonia-Prone Age Groups in Semarang, Indonesia. J. Clin. Microbiol. 51, 1614 (2013).

12. Dao, T. T. et al. Klebsiella pneumoniae Oropharyngeal Carriage in Rural and Urban Vietnam and the Effect of Alcohol Consumption. PLoS One 9, e91999 (2014).

13. Bogaert, D., De Groot, R. & Hermans, P. W. M. Streptococcus pneumoniae colonisation: the key to pneumococcal disease. Lancet Infect. Dis. 4, 144–154 (2004).

14. Faden, H. et al. Relationship between Nasopharyngeal Colonization and the Development of Otitis Media in Children. J. Infect. Dis. 175, 1440–1445 (1997).

15. Gray, B. M., Converse, G. M. & Dillon, H. C. Epidemiologic Studies of Streptococcus pneumoniae in Infants: Acquisition, Carriage, and Infection during the First 24 Months of Life. J. Infect. Dis. 142, 923–933 (1980).

16. von Eiff, C., Becker, K., Machka, K., Stammer, H. & Peters, G. Nasal Carriage as a Source of Staphylococcus aureus Bacteremia . N. Engl. J. Med. 344, 11–16 (2001).

17. Southam, D. S., Dolovich, M., O’Byrne, P. M. & Inman, M. D. Distribution of intranasal instillations in mice: Effects of volume, time, body position, and anesthesia. Am. J. Physiol. - Lung Cell. Mol. Physiol. 282, 833–839 (2002).

18. Nakao, A. et al. Intestinal carriage of methicillin-resistant Staphylococcus aureus in nasal MRSA carriers hospitalized in the neonatal intensive care unit. Antimicrob. Resist. Infect. Control 3, 1–11 (2014).

19. Raineri, E. J. M., Altulea, D. & Van Dijl, J. M. Staphylococcal trafficking and infection—from ‘nose to gut’ and back. FEMS Microbiol. Rev. 46, fuab041 (2021).

20. Acton, D. S., Tempelmans Plat-Sinnige, M. J., Van Wamel, W., De Groot, N. & Van Belkum, A. Intestinal carriage of Staphylococcus aureus: How does its frequency compare with that of nasal carriage and what is its clinical impact? Eur. J. Clin. Microbiol. Infect. Dis. 28, 115–127 (2009).

21. Perez, F., Pultz, M. J., Endimiani, A., Bonomo, R. A. & Donskey, C. J. Effect of antibiotic treatment on establishment and elimination of intestinal colonization by KPC-producing Klebsiella pneumoniae in mice. Antimicrob. Agents Chemother. 55, 2585–2589 (2011).

22. Favre-Bonté, S., Licht, T. R., Forestier, C. & Krogfelt, K. A. Klebsiella pneumoniae capsule expression is necessary for colonization of large intestines of streptomycin-treated mice. Infect. Immun. 67, 6152–6156 (1999).

23. Struve, C. & Krogfelt, K. A. Role of capsule in Klebsiella pneumoniae virulence: lack of correlation between in vitro and in vivo studies. FEMS Microbiol. Lett. 218, 149–154 (2003).

24. Young, T. M. et al. Animal Model To Study Klebsiella pneumoniae Gastrointestinal Colonization and Host-to-Host Transmission. Infect. Immun. 88, e00071–20 (2020).

25. Bray, A. S. et al. Klebsiella pneumoniae employs a type VI secretion system to overcome microbiota-mediated colonization resistance. Nat. Commun. 16, 1–17 (2025).

26. Hudson, A. W., Barnes, A. J., Bray, A. S., Ornelles, D. A. & Zafar, M. A. Klebsiella pneumoniae L-Fucose Metabolism Promotes Gastrointestinal Colonization and Modulates Its Virulence Determinants. Infect. Immun. 90, e0020622 (2022).

27. Bray, A. S. et al. MgrB-Dependent Colistin Resistance in Klebsiella pneumoniae Is Associated with an Increase in Host-to-Host Transmission. MBio 13, e0359521 (2022).

28. Barnes, A. J. et al. Ethanolamine metabolism through two genetically distinct loci enables Klebsiella pneumoniae to bypass nutritional competition in the gut. PLOS Pathog. 20, e1012189 (2024).

29. Hullahalli, K., Pritchard, J. R. & Waldor, M. K. Refined Quantification of Infection Bottlenecks and Pathogen Dissemination with STAMPR. mSystems 6, e0088721 (2021).

30. Holmes, C. L. et al. Patterns of Klebsiella pneumoniae bacteremic dissemination from the lung. Nat. Commun. 16, 785 (2025).

31. Bachman, M. A., Miller, V. L. & Weiser, J. N. Mucosal Lipocalin 2 Has Pro-Inflammatory and Iron-Sequestering Effects in Response to Bacterial Enterobactin. PLOS Pathog. 5, e1000622 (2009).

32. Gray, J. et al. Transposon mutagenesis screen in Klebsiella pneumoniae identifies genetic determinants required for growth in human urine and serum. Elife 12, RP88971 (2024).

33. Holmes, C. L. et al. Klebsiella pneumoniae causes bacteremia using factors that mediate tissue-specific fitness and resistance to oxidative stress. PLOS Pathog. 19, e1011233 (2023).

34. Jung, H. J. et al. Genome-wide screening for enteric colonization factors in carbapenem-resistant ST258 klebsiella pneumoniae. MBio 10, e02663–18 (2019).

35. Bachman, M. A. et al. Genome-wide identification of Klebsiella pneumoniae fitness genes during lung infection. MBio 6, e00775 (2015).

36. Cortés, G. et al. Molecular analysis of the contribution of the capsular polysaccharide and the lipopolysaccharide O side chain to the virulence of Klebsiella pneumoniae in a murine model of pneumonia. Infect. Immun. 70, 2583–2590 (2002).

37. Lawlor, S. et al. Identification of Klebsiella pneumoniae virulence determinants using an intranasal infection model. Mol. Microbiol. 58, 1054–1073 (2005).

38. Calderon-Gonzalez, R. et al. Modelling the Gastrointestinal Carriage of Klebsiella pneumoniae Infections. MBio 14, e0312122 (2023).

39. Paczosa, M. K. & Mecsas, J. Klebsiella pneumoniae: Going on the Offense with a Strong Defense. Microbiol. Mol. Biol. Rev. 80, 629–661 (2016).

40. Russo, T. A. & Marr, C. M. Hypervirulent Klebsiella pneumoniae. Clin. Microbiol. Rev. 32, e00001–19 (2019).

41. DeLeo, F. R. et al. Molecular dissection of the evolution of carbapenem-resistant multilocus sequence type 258 Klebsiella pneumoniae. Proc. Natl. Acad. Sci. U. S. A. 111, 4988–4993 (2014).

42. Green, S. I. et al. Bacteriophages from ExPEC Reservoirs Kill Pandemic Multidrug-Resistant Strains of Clonal Group ST131 in Animal Models of Bacteremia. Sci. Rep. 7, 46151 (2017).

43. Teo, T. H. et al. Differential mucosal tropism and dissemination of classical and hypervirulent Klebsiella pneumoniae infection. iScience 27, 108875 (2024).

44. Lau, H. Y., Huffnagle, G. B. & Moore, T. A. Host and microbiota factors that control Klebsiella pneumoniae mucosal colonization in mice. Microbes Infect. 10, 1283–1290 (2008).

45. Aristodimou, A., Raptopoulos, Z., Georgiou, G., Xenofontos, E. & Dramiotou, L. Acute mastoiditis caused by Klebsiella pneumoniae carbapenemase (KPC) producing bacteria – an atypical cause. GMS Hyg. Infect. Control 21, Doc10 (2026).

46. Yang, T. H., Kuo, S. T. & Young, Y. H. Necrotizing external otitis in a patient caused by Klebsiella pneumoniae. Eur. Arch. Oto-Rhino-Laryngology Head Neck 263, 344–346 (2006).

47. Lawlor, M. S., O’Connor, C. & Miller, V. L. Yersiniabactin is a virulence factor for Klebsiella pneumoniae during pulmonary infection. Infect. Immun. 75, 1463–1472 (2007).

48. Agard, M. J., Ozer, E. A., Morris, A. R., Piseaux, R. & Hauser, A. R. A genomic approach to identify klebsiella pneumoniae and acinetobacter baumannii strains with enhanced competitive fitness in the lungs during multistrain pneumonia. Infect. Immun. 87, e00871–18 (2019).

49. Wolff, N. S., Jacobs, M. C., Wiersinga, W. J. & Hugenholtz, F. Pulmonary and intestinal microbiota dynamics during Gram-negative pneumonia-derived sepsis. Intensive Care Med. Exp. 9, 1–14 (2021).

50. Merrell, D. S. et al. Host-induced epidemic spread of the cholera bacterium. Nature 417, 642–645 (2002).

51. Alam, A. et al. Hyperinfectivity of human-passaged Vibrio cholerae can be modeled by growth in the infant mouse. Infect. Immun. 73, 6674–6679 (2005).

52. Wiles, S., Dougan, G. & Frankel, G. Emergence of a ‘hyperinfectious’ bacterial state after passage of Citrobacter rodentium through the host gastrointestinal tract. Cell. Microbiol. 7, 1163–1172 (2005).

53. Lima, A. B. M., Leão, L. S. N. de O., Oliveira, L. S. da C. & Pimenta, F. C. Nasopharyngeal Gram-Negative bacilli colonization in brazilian children attending day-care centers. Brazilian J. Microbiol. 41, 24 (2010).

54. Glück, U. & Gebbers, J. O. The nose as bacterial reservoir: Important differences between the vestibule and cavity. Laryngoscope 110, 426–428 (2000).

55. Wolf, B. et al. Striking differences in the nasopharyngeal flora of healthy Angolan, Brazilian and Dutch children less than 5 years old. Ann. Trop. Paediatr. 19, 287–292 (1999).

56. Aggarwal, D. et al. Large-scale characterisation of the nasal microbiome redefines Staphylococcus aureus colonisation status. Nat. Commun. 16, 10415- (2025).

57. Parente, D. M., Cunha, C. B., Mylonakis, E. & Timbrook, T. T. The Clinical Utility of Methicillin-Resistant Staphylococcus aureus (MRSA) Nasal Screening to Rule Out MRSA Pneumonia: A Diagnostic Meta-analysis With Antimicrobial Stewardship Implications. Clin. Infect. Dis. 67, 1–7 (2018).

58. Holländer, R., Ebke, M., Barck, H. & Pritzbuer, E. Von. Asymptomatic carriage of Klebsiella pneumoniae producingextended-spectrum b-lactamase by patientsin a neurological early rehabilitation unit: Management of an outbreak. J. Hosp. Infect. 48, 207–213 (2001).

59. Palacios, M., Broberg, C. A., Walker, K. A. & Miller, V. L. A Serendipitous Mutation Reveals the Severe Virulence Defect of a Klebsiella pneumoniae fepB Mutant. mSphere 2, e00341–17 (2017).

60. Walker, K. A., Treat, L. P., Sepúlveda, V. E. & Miller, V. L. The small protein RmpD drives hypermucoviscosity in Klebsiella pneumoniae. MBio 11, 1–14 (2020).

61. Giorgio, R. T., Le, M. T., Zhang, T., Holmes, C. L. & Hullahalli, K. Accurate interpretation of within-host dissemination using barcoded bacteria. mSystems 11, e0146025 (2026).

