## Supplemental Code File for "Nasopharyngeal colonization by *Klebsiella pneumoniae* promotes gastrointestinal carriage"

### Supplementary code file for manuscript entitled: Nasopharyngeal colonization by Klebsiella pneumoniae promotes gastrointestinal carriage


Rina Matsuda, A. Scott Bray, Nathanael Mathew, Alfredo Calderon-Macedo, Noah Bassinger, Mohamed R. Kady, George I. Balazs, Brian W. Simons, Matthew K. Waldor, Kathryn A. Patras, Karthik Hullahalli, Robert A. Britton, Caitlyn L. Holmes


produced on *2026-12-10*

#### Contents



**1 Introduction** **1**

**2 R packages used** **1**

**3 Preprocessing** **2**

**4 Stacked bar plots** **3**

- Section 1: Day 14 (Figure 2F) . . . 3
- Section 2: 4 hours, day 1, day 4 (Supplemental Figure 3) . . . 9

**5 Session info** **30**



#### 1 Introduction

Analysis of individual barcode abundance from STAMPR data. Uses the abundance tables from the STAMPR pipeline output to generate stacked bar plots.

---

#### 2 R packages used

Packages used are listed under each section. All packages used are available from the Comprehensive R Archive Network (CRAN) or Github.

---

### 3 Preprocessing

```r
library(readxl)

# Read barcode abundance data
barcode_df <- read.csv(
  "barcodes_no_label.csv",
  row.names = 1,
  check.names = FALSE
)

# Read sample metadata
metadata_df <- as.data.frame(
  read_excel("sample_labels.xlsx", sheet = "Sheet1")
)
rownames(metadata_df) <- metadata_df$Sample
metadata_df$Sample <- NULL

# Subset barcode data by group
groups <- sort(unique(metadata_df$group))

# Build a named list: one barcode dataframe per group
barcode_by_group <- setNames(
  lapply(groups, function(g) {
    samples <- rownames(metadata_df[metadata_df$group == g, ])
    barcode_df[ , samples, drop = FALSE]
  }),
  as.character(groups)
)

# Matching named list for metadata subsets
metadata_by_group <- setNames(
  lapply(groups, function(g) {
    metadata_df[metadata_df$group == g, ]
  }),
  as.character(groups)
)

# Remove all zero abundance barcodes from each mouse
barcode_by_group_filtered <- lapply(barcode_by_group, function(df) {
  df[rowSums(df) > 0, , drop = FALSE]
})

for (g in names(barcode_by_group_filtered)) {
  cat(sprintf(
    "Mouse %-3s: %d barcodes retained (was %d)\n",
    g,
    nrow(barcode_by_group_filtered[[g]]),
    nrow(barcode_by_group[[g]])
  ))
}
```

```
## Mouse 1  : 80 barcodes retained (was 76722)
```

```
## Mouse 2  : 10 barcodes retained (was 76722)
## Mouse 3  : 83 barcodes retained (was 76722)
## Mouse 4  : 1 barcodes retained (was 76722)
## Mouse 5  : 1004 barcodes retained (was 76722)
## Mouse 6  : 21 barcodes retained (was 76722)
## Mouse 7  : 4 barcodes retained (was 76722)
## Mouse 8  : 1 barcodes retained (was 76722)
## Mouse 9  : 13200 barcodes retained (was 76722)
## Mouse 10 : 11993 barcodes retained (was 76722)
## Mouse 11 : 7137 barcodes retained (was 76722)
## Mouse 12 : 9490 barcodes retained (was 76722)
## Mouse 13 : 21863 barcodes retained (was 76722)
## Mouse 14 : 371 barcodes retained (was 76722)
## Mouse 15 : 509 barcodes retained (was 76722)
## Mouse 16 : 106 barcodes retained (was 76722)
## Mouse 17 : 61 barcodes retained (was 76722)
## Mouse 18 : 52 barcodes retained (was 76722)
## Mouse 19 : 9 barcodes retained (was 76722)
## Mouse 20 : 539 barcodes retained (was 76722)
## Mouse 21 : 5 barcodes retained (was 76722)
## Mouse 22 : 343 barcodes retained (was 76722)
## Mouse 23 : 1 barcodes retained (was 76722)
## Mouse 24 : 11 barcodes retained (was 76722)
## Mouse 25 : 4 barcodes retained (was 76722)
```

All zero abundance barcodes were removed prior to plotting on stacked barplots.

### 4 Stacked bar plots

#### Section 1: Day 14 (Figure 2F)

```r
library(ggplot2)
library(tidyr)
library(dplyr)
library(RColorBrewer)

# Omit all samples except day 14
omit_groups <- as.character(c(
  1, 2, 3, 5, 6, 9, 10, 11, 12, 13, 14,
  15, 16, 17, 18, 19, 20, 21, 22, 23
))

# Define organ order
organ_order <- c("N", "Lu", "E", "Tr", "Sto", "SI", "Ce", "Col")

# Generate 5000 evenly spaced colors
base_colors <- colorRampPalette(c(
  RColorBrewer::brewer.pal(9, "Set1"),
  RColorBrewer::brewer.pal(8, "Dark2"),
  RColorBrewer::brewer.pal(12, "Set3")
))(5000)
```

```r
# Interleave to scatter similar hues
base_colors <- base_colors[
  order(sin(seq(1, 5000)) * cos(seq(1, 5000)))
]

# Generate figures
for (g in names(barcode_by_group_filtered)) {

  if (g %in% omit_groups) next

  n_colors_g <- nrow(barcode_by_group_filtered[[g]])

  # Change colors between graphs by offsetting starting position by 47 per graph
  offset <- (as.integer(g) * 47) %% 5000
  indices <- round(seq(1, 5000, length.out = n_colors_g))
  indices <- (indices + offset - 1) %% 5000 + 1  # shift indices by offset, wrap at 5000
  group_colors <- base_colors[indices]

  g_long <- barcode_by_group_filtered[[g]] %>%
    tibble::rownames_to_column("barcode") %>%
    pivot_longer(-barcode, names_to = "sample", values_to = "abundance") %>%
    left_join(
      tibble::rownames_to_column(metadata_by_group[[g]], "sample")[, c("sample", "organ")],
      by = "sample"
    ) %>%
    group_by(sample) %>%
    mutate(
      relative_abundance = abundance / sum(abundance) * 100,
      organ = factor(organ, levels = organ_order)
    ) %>%
    ungroup()

  p <- ggplot(g_long, aes(x = organ, y = relative_abundance, fill = barcode)) +
    geom_bar(stat = "identity") +
    scale_fill_manual(
      values = group_colors,
      labels = function(x) sub("pSM1_DADA_00", "", x)
    ) +
    scale_x_discrete(labels = c(
      "N"   = "Nose",
      "Lu"  = "Lung",
      "E"   = "Esophagus",
      "Tr"  = "Trachea",
      "Sto" = "Stomach",
      "SI"  = "Ileum",
      "Ce"  = "Cecum",
      "Col" = "Colon"
    )) +
    labs(
      title = paste("Mouse", g),
      x = "",
      y = "Relative Abundance (%)",
      fill = "Barcode"
```

```r
    ) +
    theme_bw() +
    theme(
      legend.position = "right",
      axis.text = element_text(size = 16, color = "black"),
      legend.text = element_text(size = 12),
      legend.title = element_text(size = 14),
      axis.text.x = element_text(size = 16, angle = 90, vjust = 0.5, hjust = 1),
      axis.title = element_text(size = 16),
      plot.title = element_text(hjust = 0.5, size = 16, face = "bold"),
      panel.grid = element_blank()
    )

    print(p)

  ggsave(
    filename = paste0("barcode_abundance_group_", g, "_day 14.pdf"),
    plot = p,
    width = 3.5,
    height = 6
  )

}
```

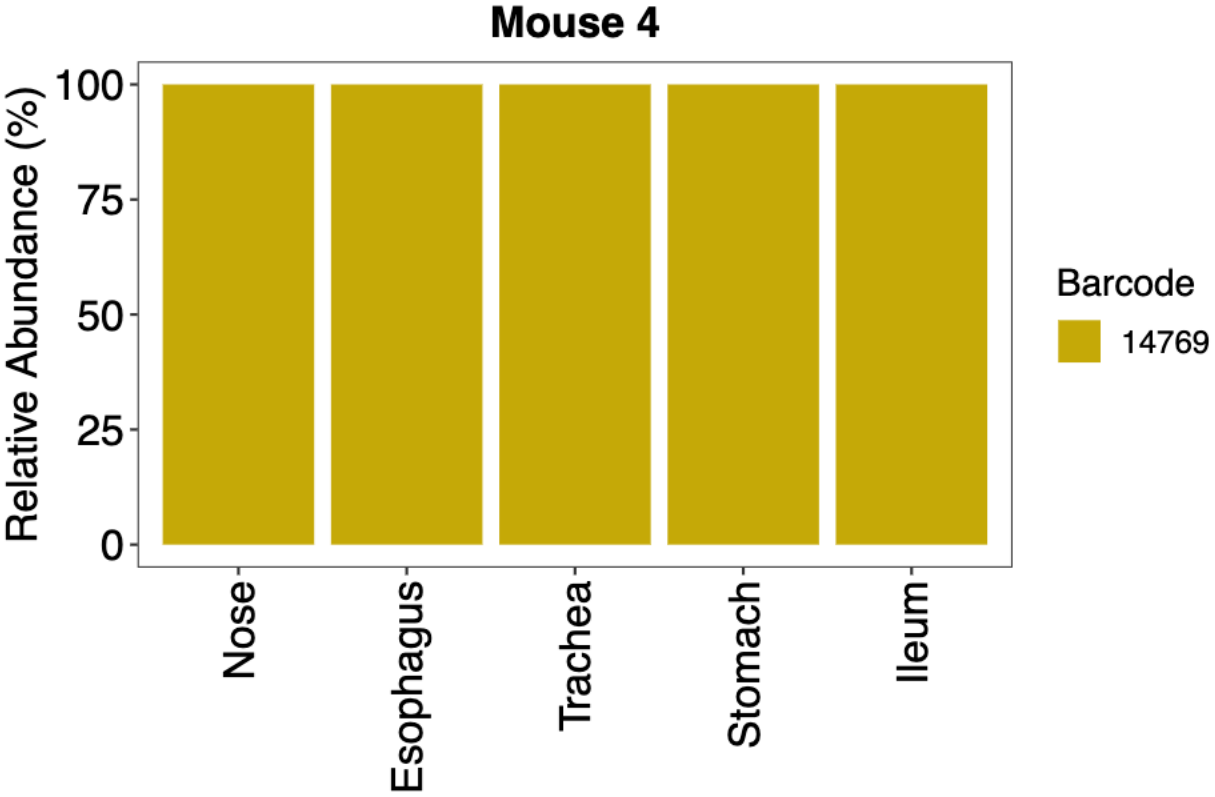

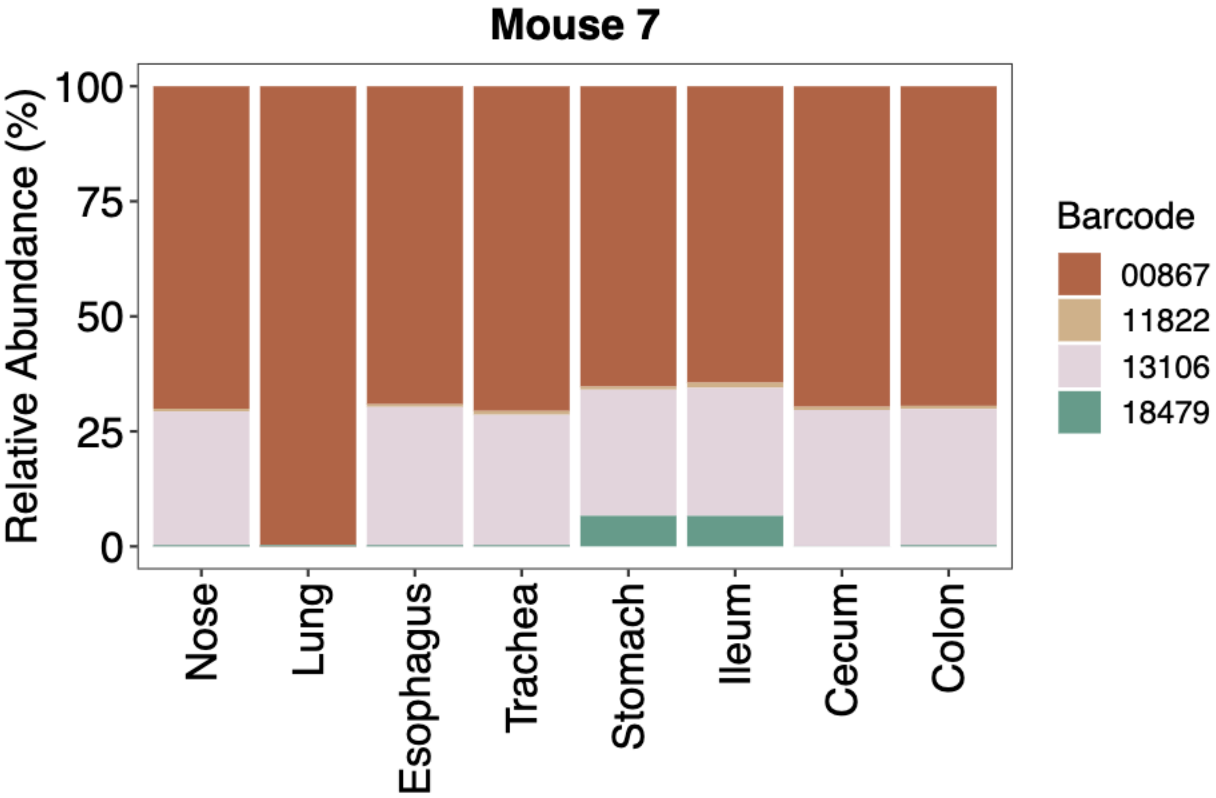

Mouse 7
Relative Abundance (%)
100
75
50
25
0
Nose
Lung
Esophagus
Trachea
Stomach
Ileum
Cecum
Colon
Barcode
00867
11822
13106
18479

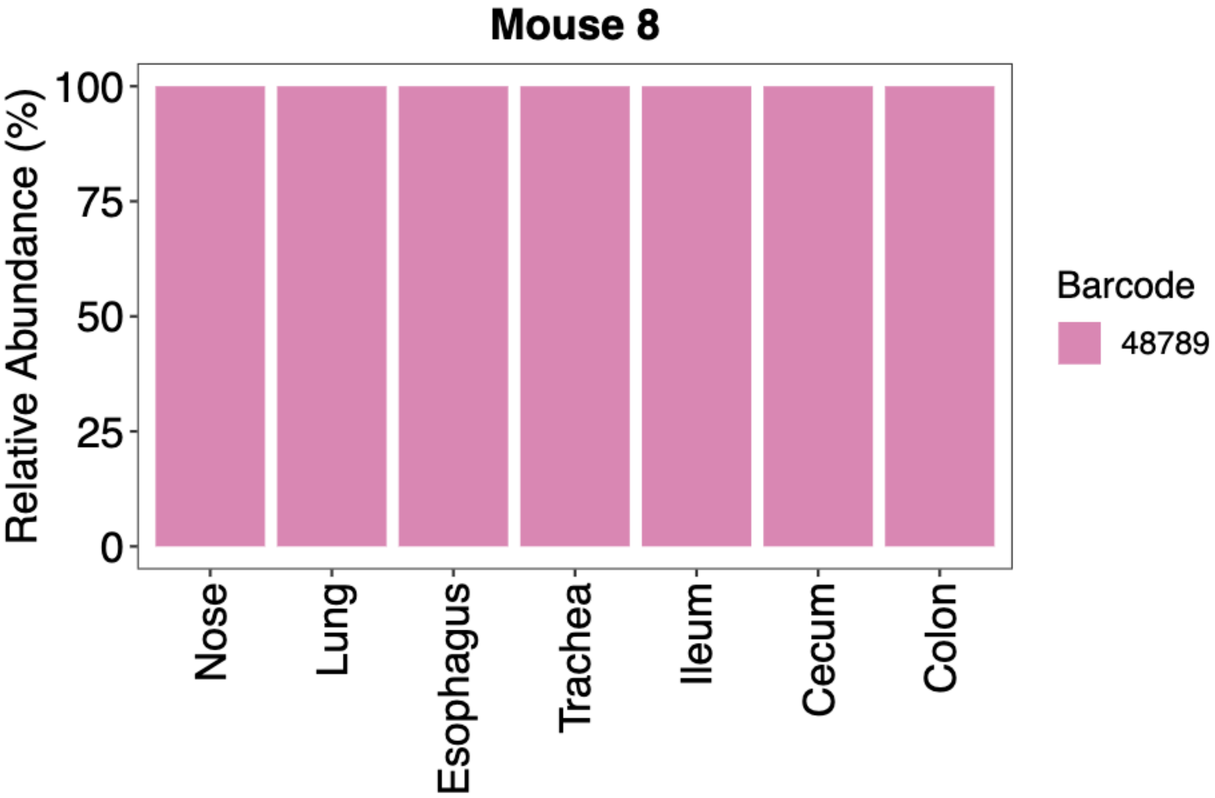

Mouse 8
Relative Abundance (%)
100
75
50
25
0
Nose
Lung
Esophagus
Trachea
Ileum
Cecum
Colon
Barcode
48789

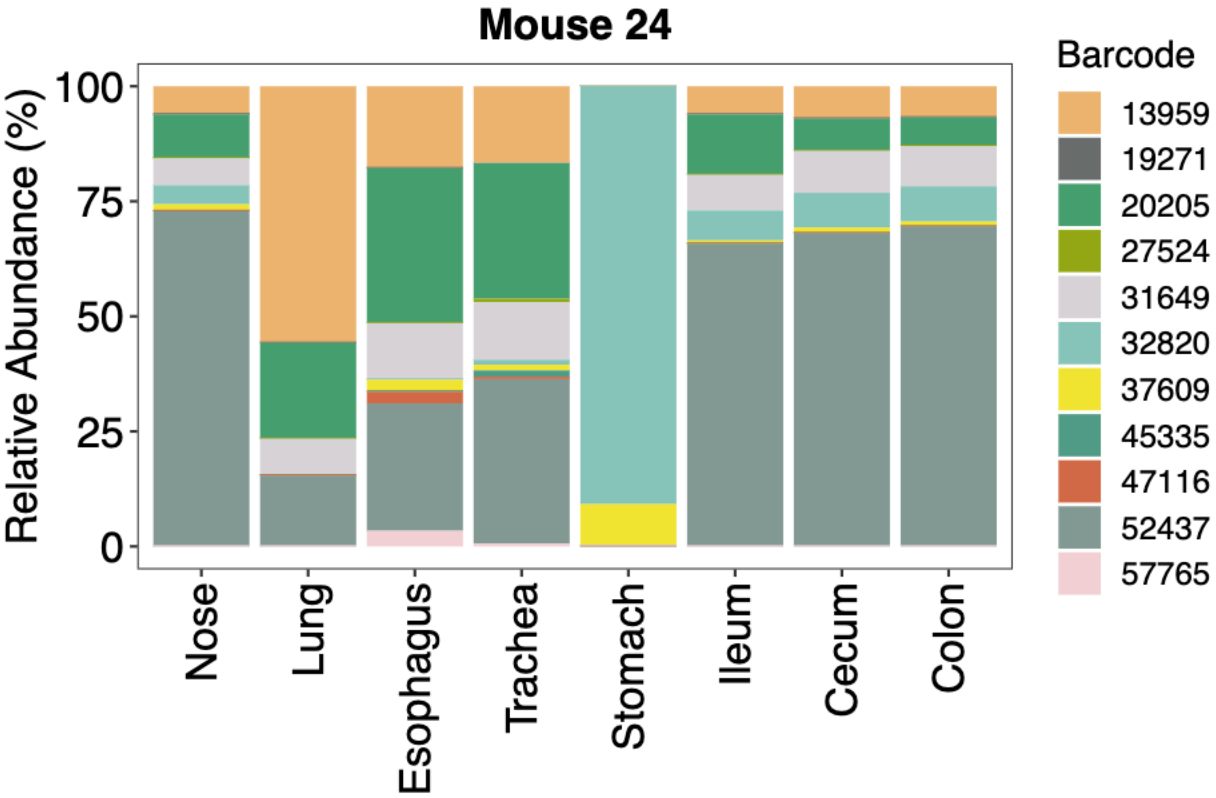

Mouse 24
Relative Abundance (%)
100
75
50
25
0
Nose
Lung
Esophagus
Trachea
Stomach
Ileum
Cecum
Colon
Barcode
13959
19271
20205
27524
31649
32820
37609
45335
47116
52437
57765

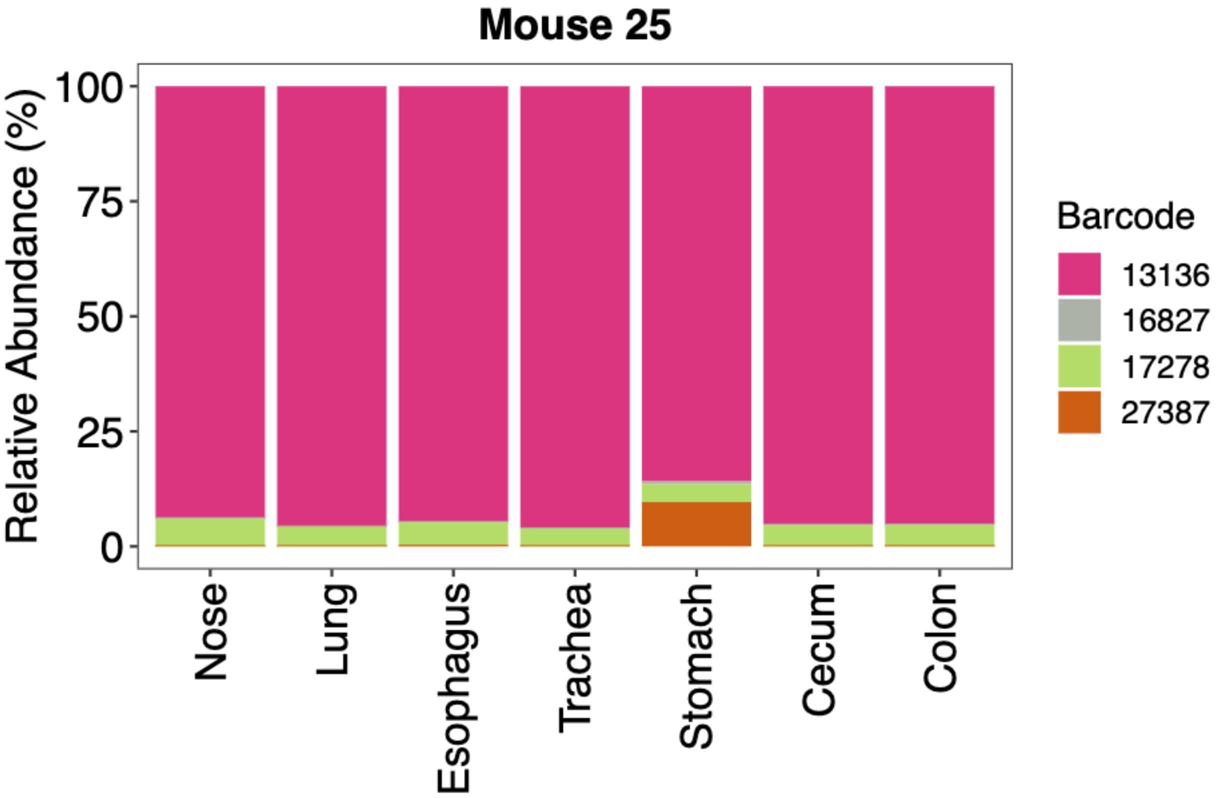


#### Section 2: 4 hours, day 1, day 4 (Supplemental Figure 3)

```r
library(ggplot2)
library(tidyr)
library(dplyr)
library(RColorBrewer)

# Omit all day 14 samples
omit_groups <- as.character(c(4, 7, 8, 24, 25))

# Generate stacked bar plots
for (g in names(barcode_by_group_filtered)) {

  if (g %in% omit_groups) next

  n_colors_g <- nrow(barcode_by_group_filtered[[g]])

  # Offset starting position by 47 per group, wrapping around with %%
  offset <- (as.integer(g) * 47) %% 5000
  indices <- round(seq(1, 5000, length.out = n_colors_g))
  indices <- (indices + offset - 1) %% 5000 + 1
  group_colors <- base_colors[indices]

  # Get timepoint for each mouse for title label
```

```r
timepoint <- unique(metadata_by_group[[g]]$day)

g_long <- barcode_by_group_filtered[[g]] %>%
  tibble::rownames_to_column("barcode") %>%
  pivot_longer(-barcode, names_to = "sample", values_to = "abundance") %>%
  left_join(
    tibble::rownames_to_column(metadata_by_group[[g]], "sample")[, c("sample", "organ")],
    by = "sample"
  ) %>%
  group_by(sample) %>%
  mutate(
    relative_abundance = abundance / sum(abundance) * 100,
    organ = factor(organ, levels = organ_order)
  ) %>%
  ungroup()

p <- ggplot(g_long, aes(x = organ, y = relative_abundance, fill = barcode)) +
  geom_bar(stat = "identity") +
  scale_fill_manual(
    values = group_colors,
    labels = function(x) sub("pSM1_DADA_00", "", x)
  ) +
  scale_x_discrete(labels = c(
    "N"   = "Nose",
    "Lu"  = "Lung",
    "E"   = "Esophagus",
    "Tr"  = "Trachea",
    "Sto" = "Stomach",
    "SI"  = "Ileum",
    "Ce"  = "Cecum",
    "Col" = "Colon"
  )) +
  labs(
    title = paste0("Mouse ", g, " (", paste(timepoint, collapse = "/"), ")"),
    x = "",
    y = "Relative Abundance (%)",
    fill = "Barcode"
  ) +
  theme_bw() +
  theme(
    legend.position = "none",
    axis.text = element_text(size = 16, color = "black"),
    legend.text = element_text(size = 12),
    legend.title = element_text(size = 14),
    axis.text.x = element_text(size = 16, angle = 90, vjust = 0.5, hjust = 1),
    axis.title = element_text(size = 16),
    plot.title = element_text(hjust = 0.5, size = 16, face = "bold"),
    panel.grid = element_blank()
  )

print(p)

ggsave(
```

```
    filename = paste0("barcode_abundance_group_", g, "_", timepoint, "_no_labels.pdf"),
    plot = p,
    width = 3.5,
    height = 6
  )
}
```

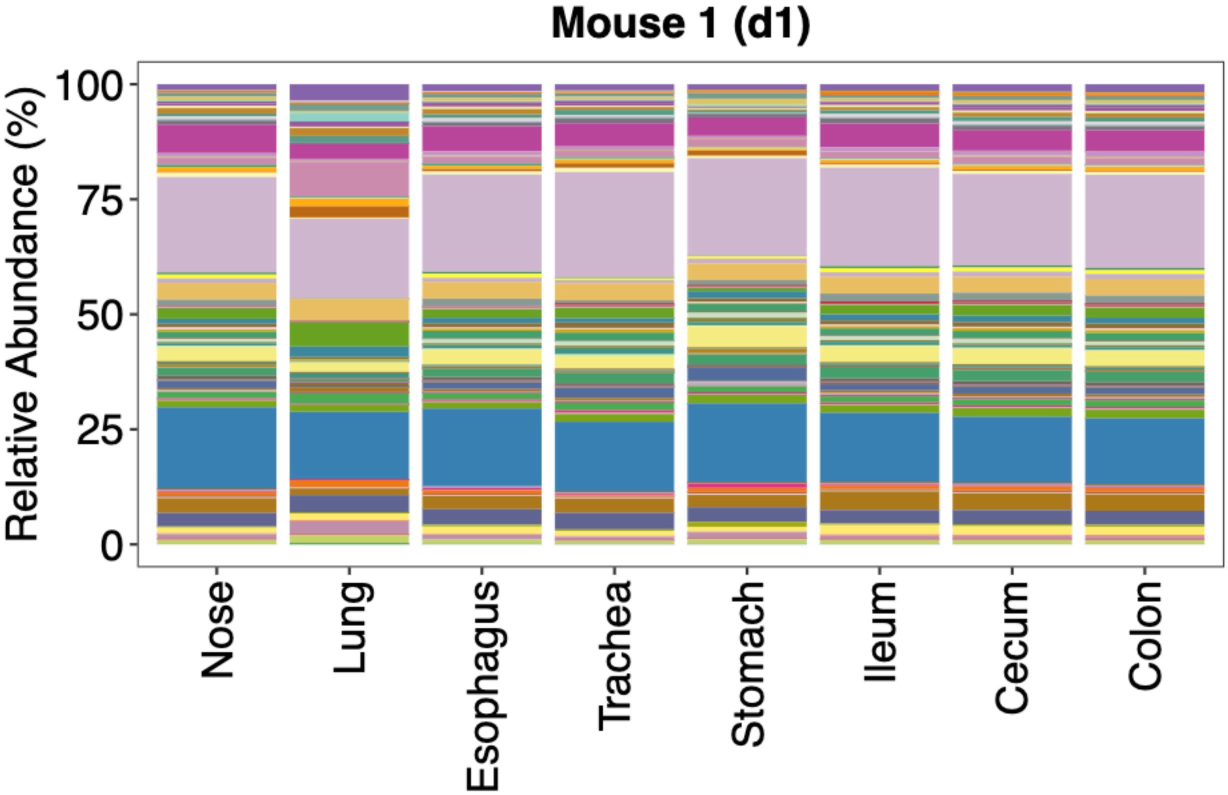

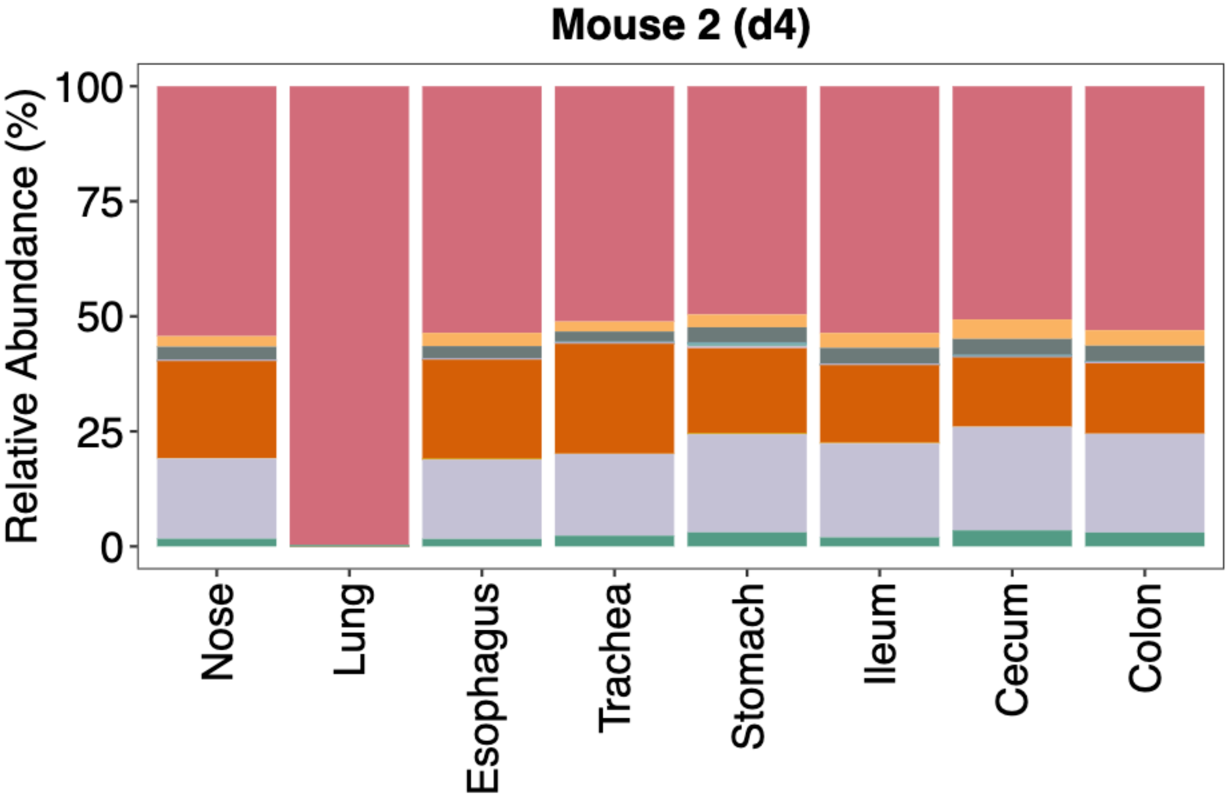

Mouse 2 (d4)
Relative Abundance (%)
100
75
50
25
0
Nose
Lung
Esophagus
Trachea
Stomach
Ileum
Cecum
Colon

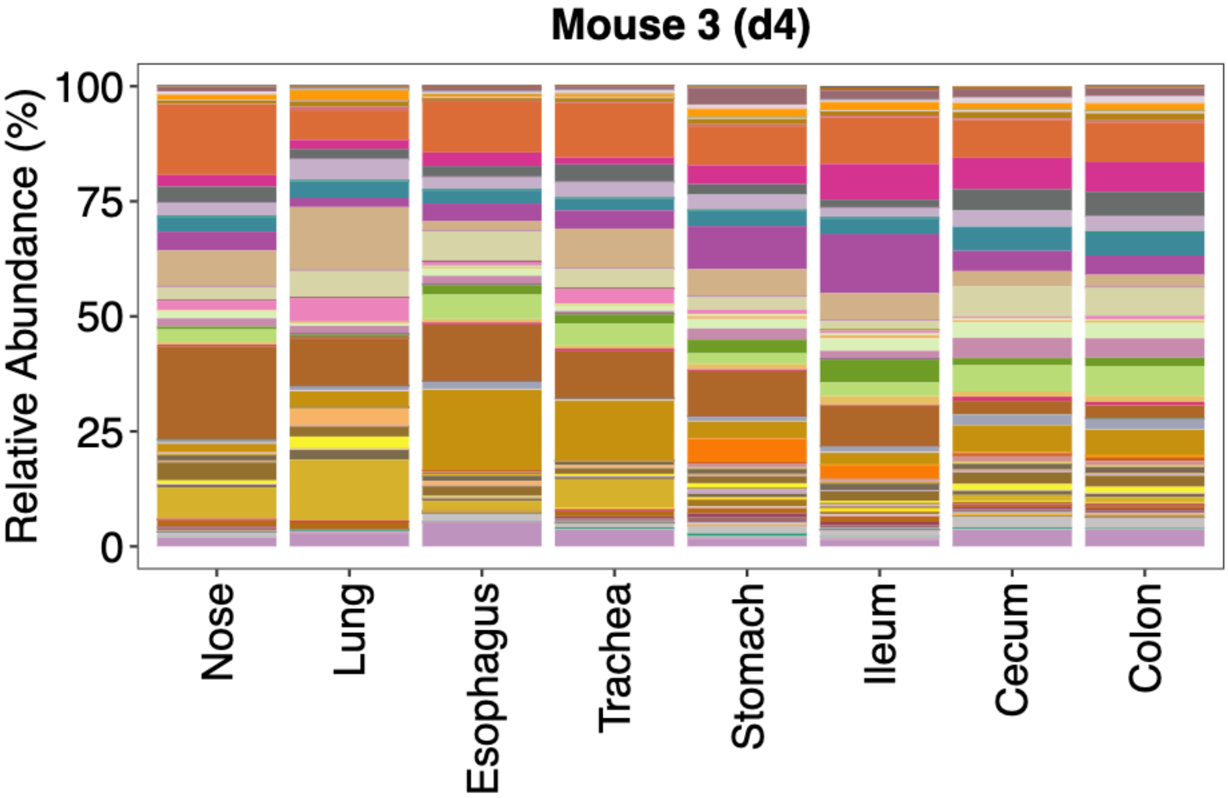

Mouse 3 (d4)
Relative Abundance (%)
100
75
50
25
0
Nose
Lung
Esophagus
Trachea
Stomach
Ileum
Cecum
Colon

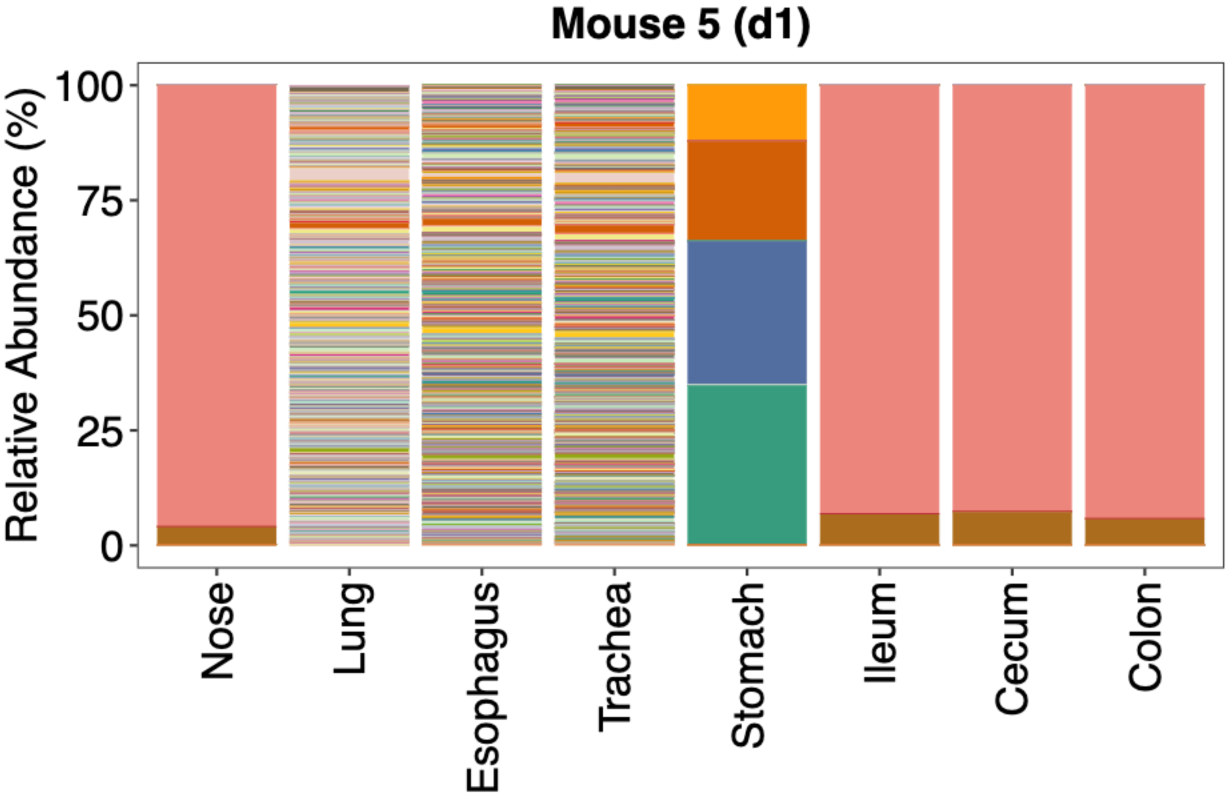

Mouse 5 (d1)
Relative Abundance (%)
100
75
50
25
0
Nose
Lung
Esophagus
Trachea
Stomach
Ileum
Cecum
Colon

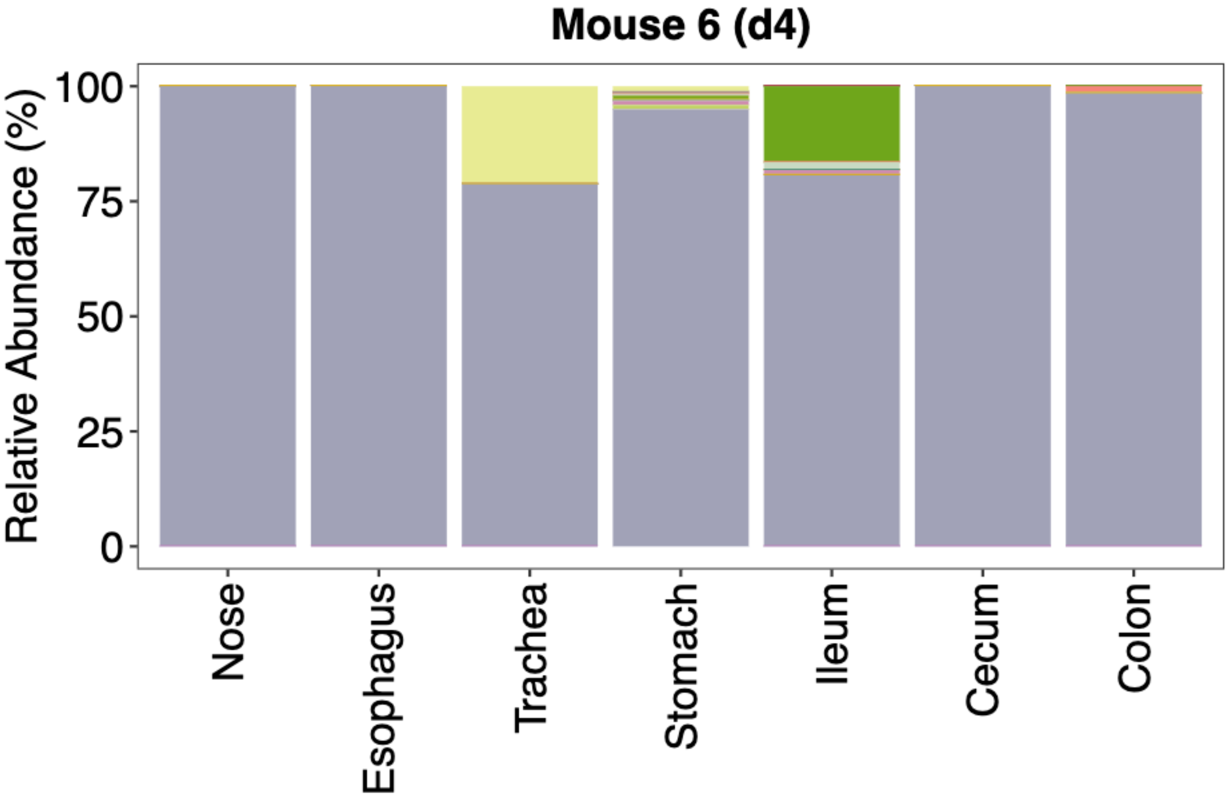

Mouse 6 (d4)
Relative Abundance (%)
100
75
50
25
0
Nose
Esophagus
Trachea
Stomach
Ileum
Cecum
Colon

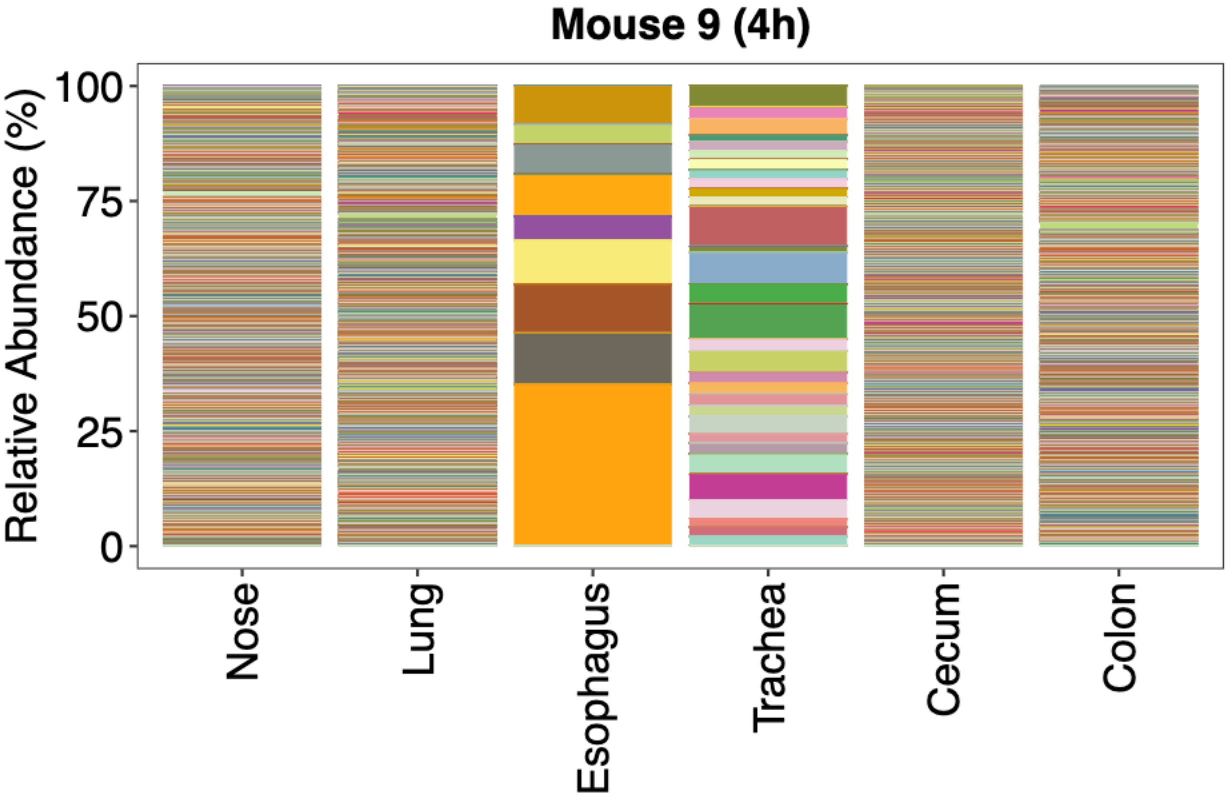

Mouse 9 (4h)
Relative Abundance (%)
100
75
50
25
0
Nose
Lung
Esophagus
Trachea
Cecum
Colon

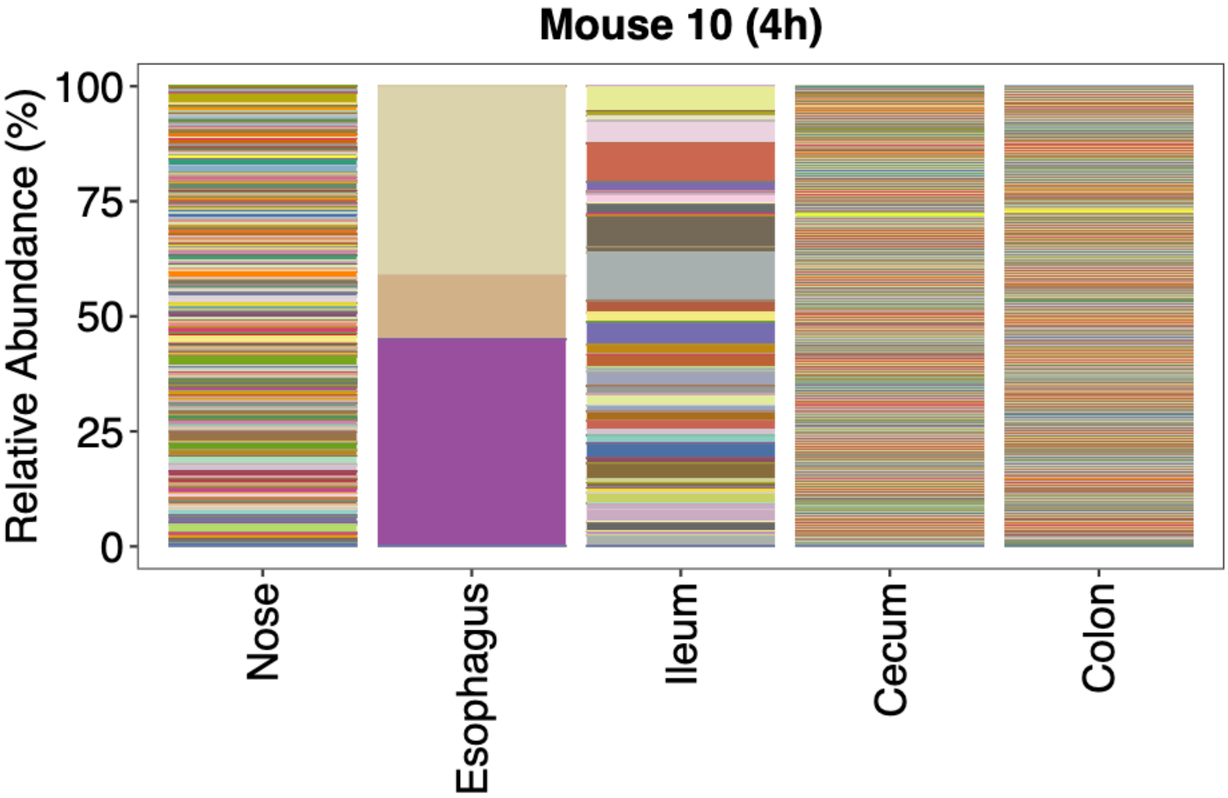

Mouse 10 (4h)
Relative Abundance (%)
100
75
50
25
0
Nose
Esophagus
Ileum
Cecum
Colon

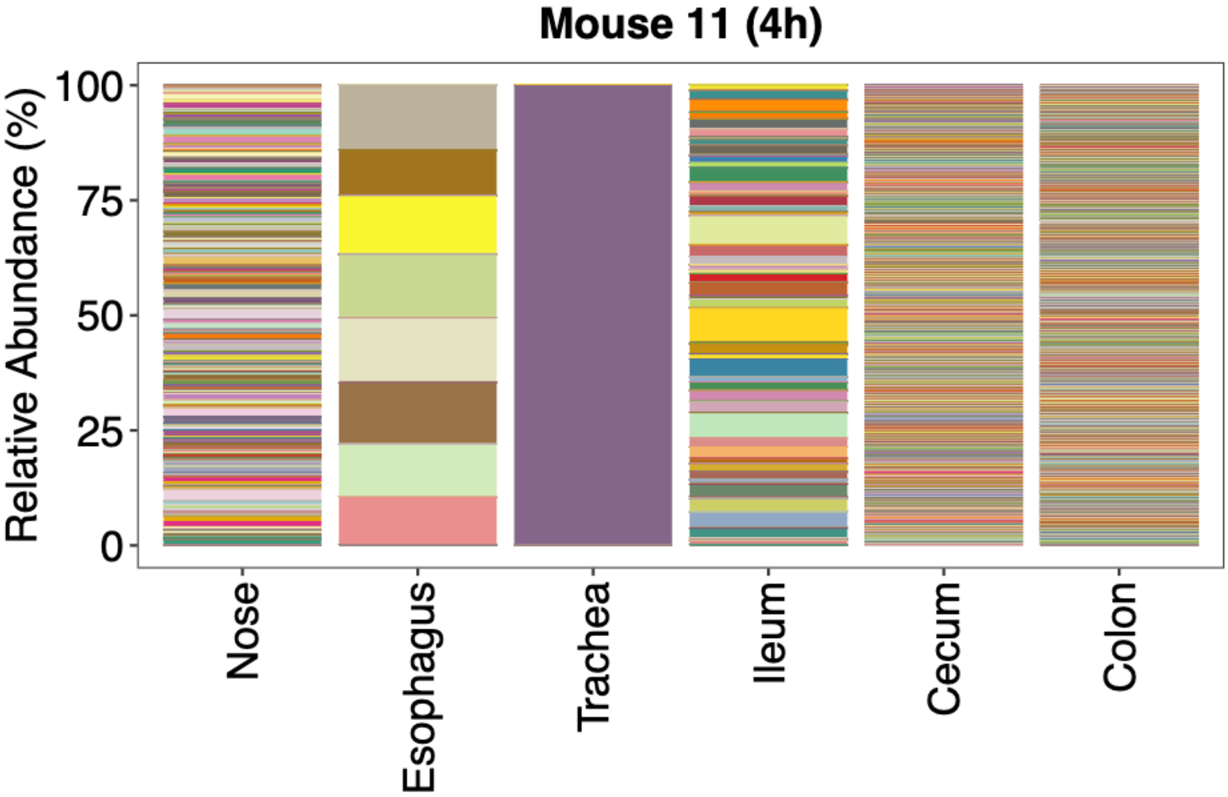

Mouse 11 (4h)
Relative Abundance (%)
100
75
50
25
0
Nose
Esophagus
Trachea
Ileum
Cecum
Colon

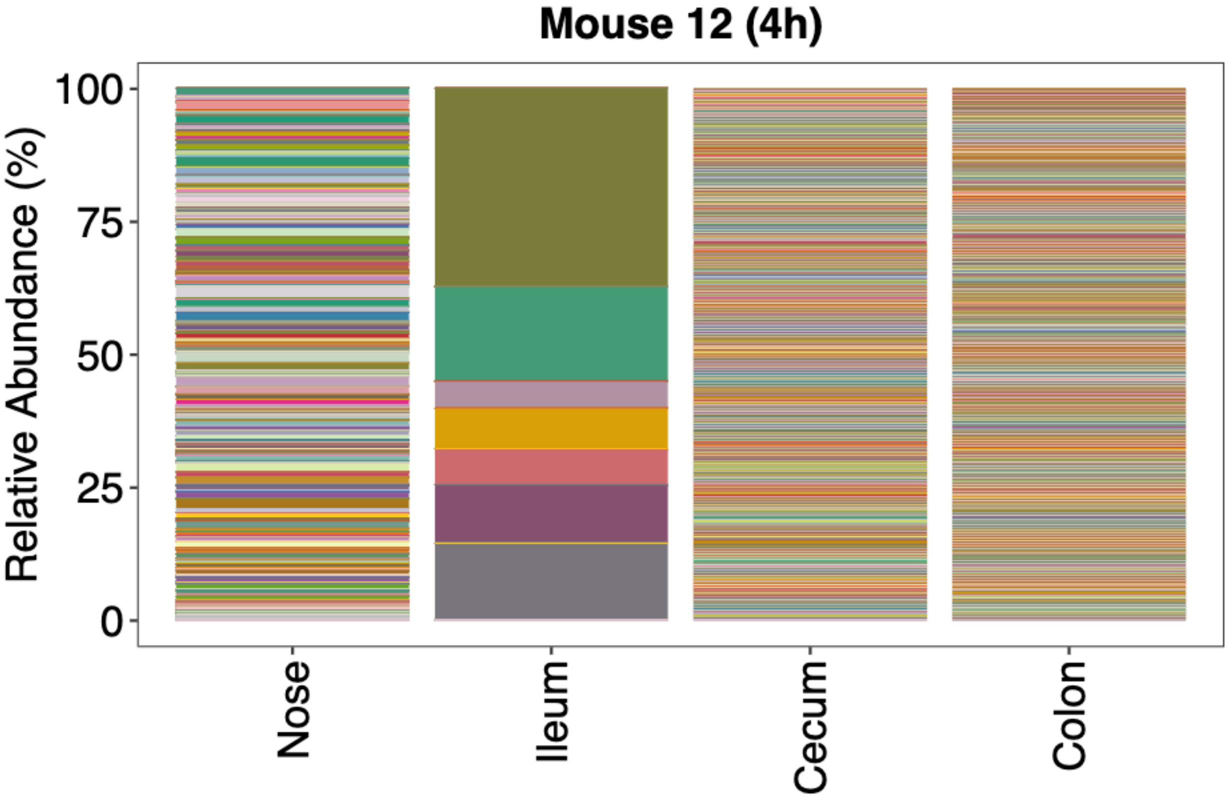

Mouse 12 (4h)
Relative Abundance (%)
100
75
50
25
0
Nose
Ileum
Cecum
Colon

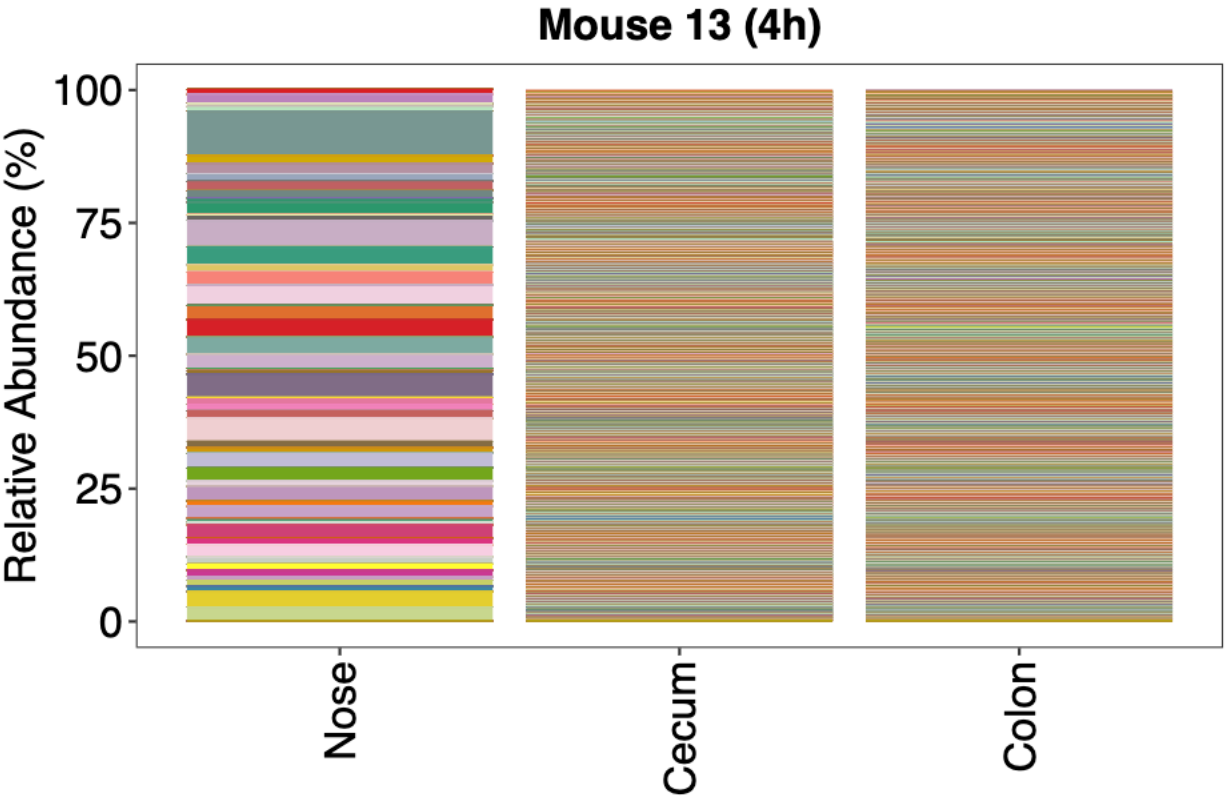

Mouse 13 (4h)
Relative Abundance (%)
100
75
50
25
0
Nose
Cecum
Colon

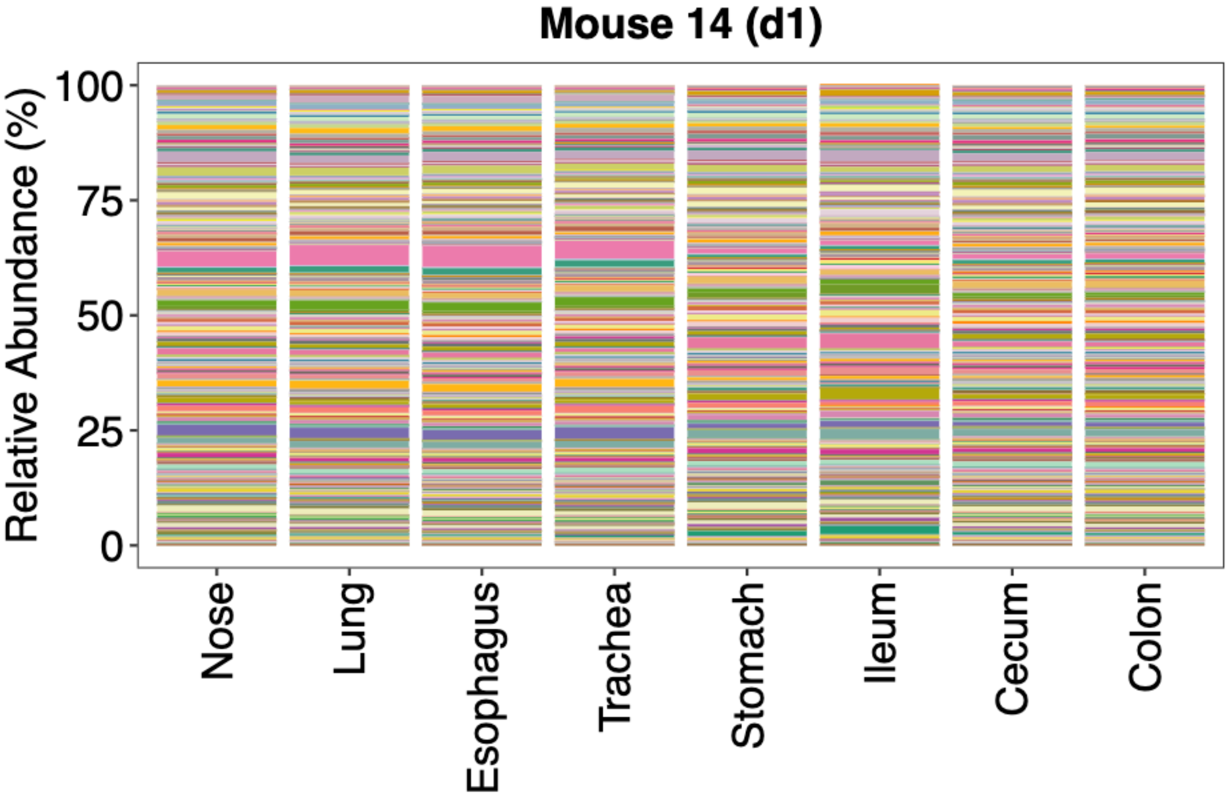

Mouse 14 (d1)
Relative Abundance (%)
100
75
50
25
0
Nose
Lung
Esophagus
Trachea
Stomach
Ileum
Cecum
Colon

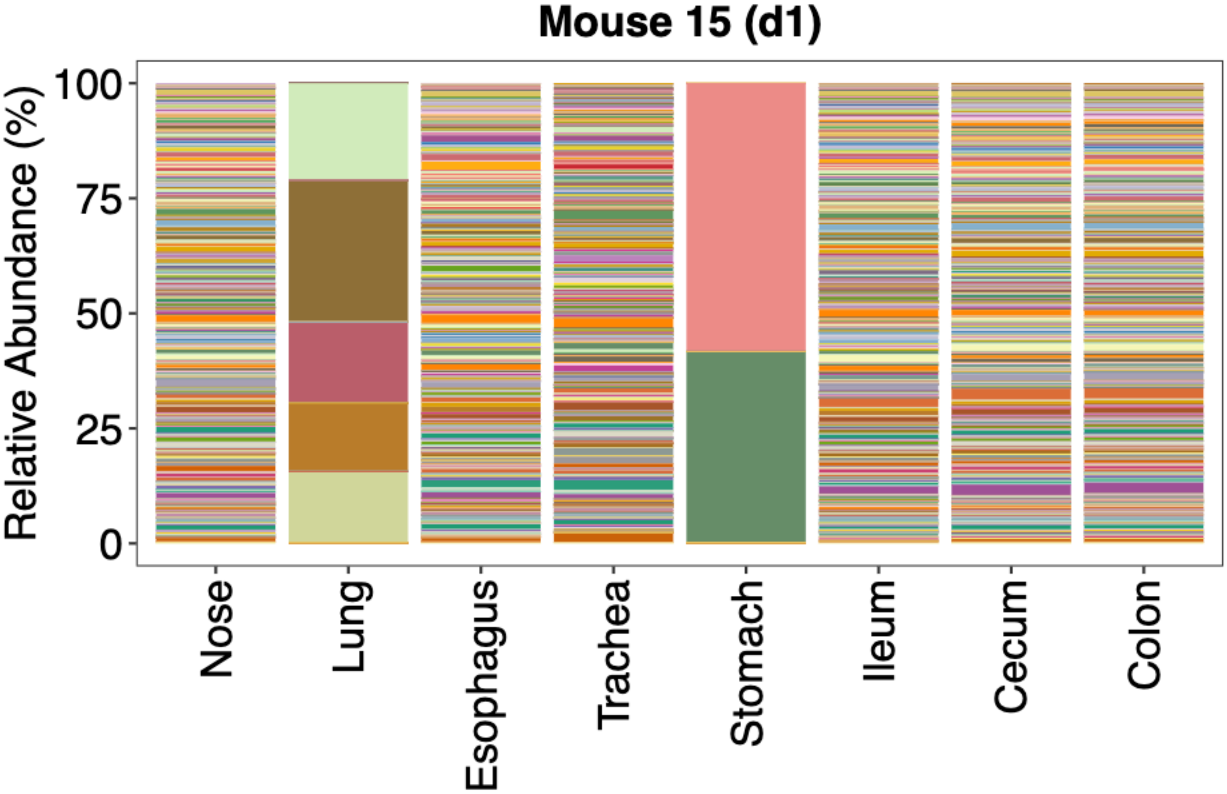

Mouse 15 (d1)
Relative Abundance (%)
100
75
50
25
0
Nose
Lung
Esophagus
Trachea
Stomach
Ileum
Cecum
Colon

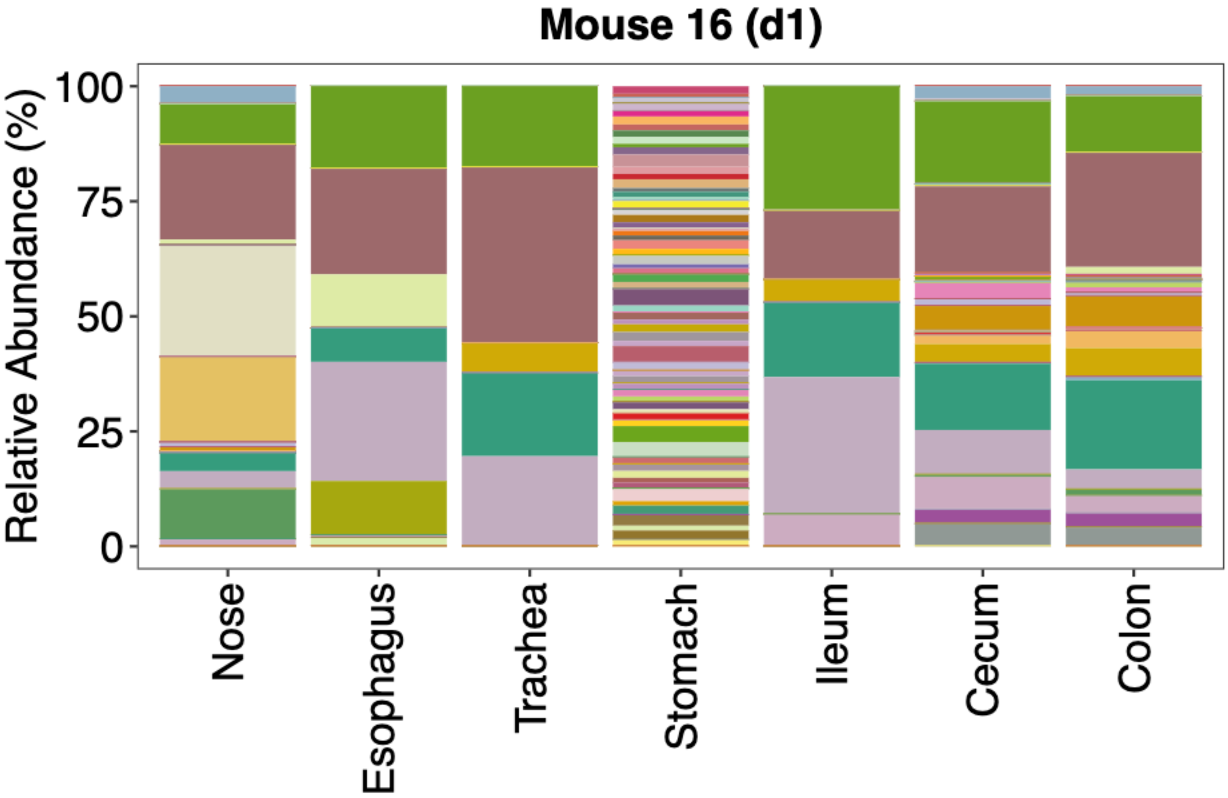

Mouse 16 (d1)
Relative Abundance (%)
100
75
50
25
0
Nose
Esophagus
Trachea
Stomach
Ileum
Cecum
Colon

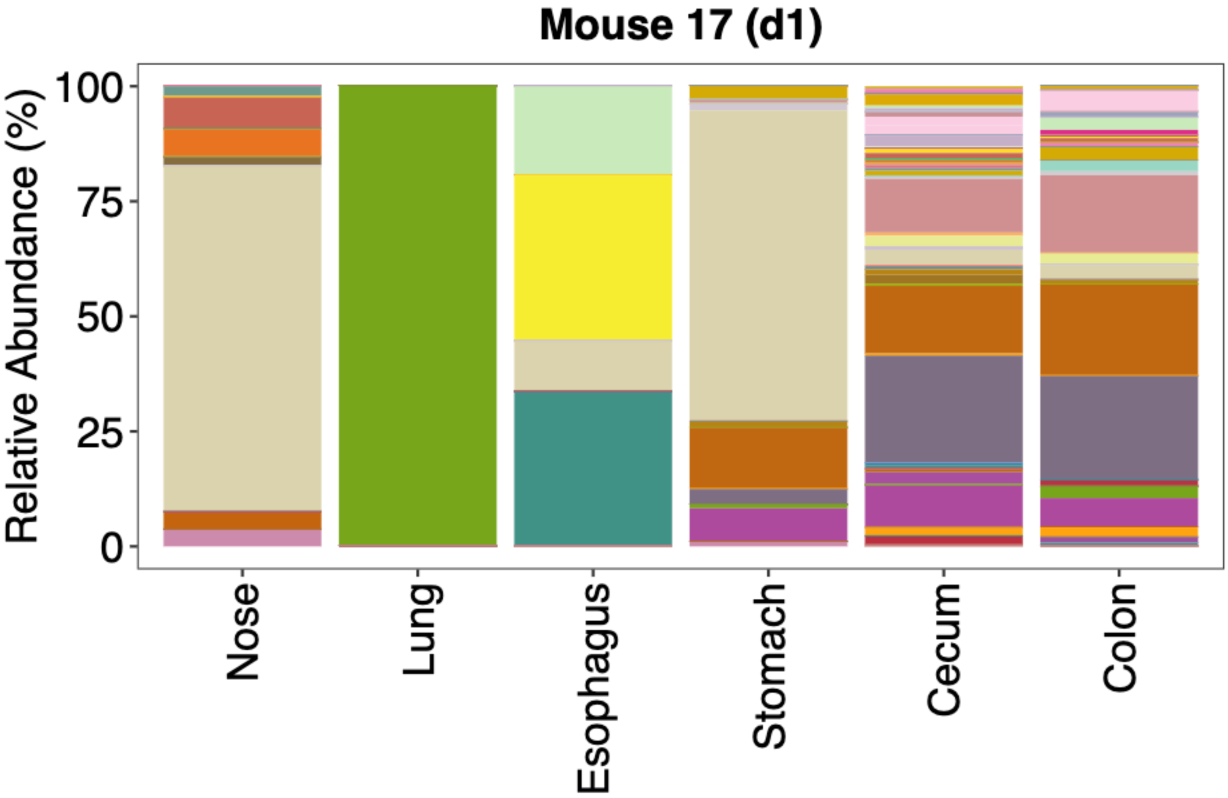

Mouse 17 (d1)
Relative Abundance (%)
100
75
50
25
0
Nose
Lung
Esophagus
Stomach
Cecum
Colon

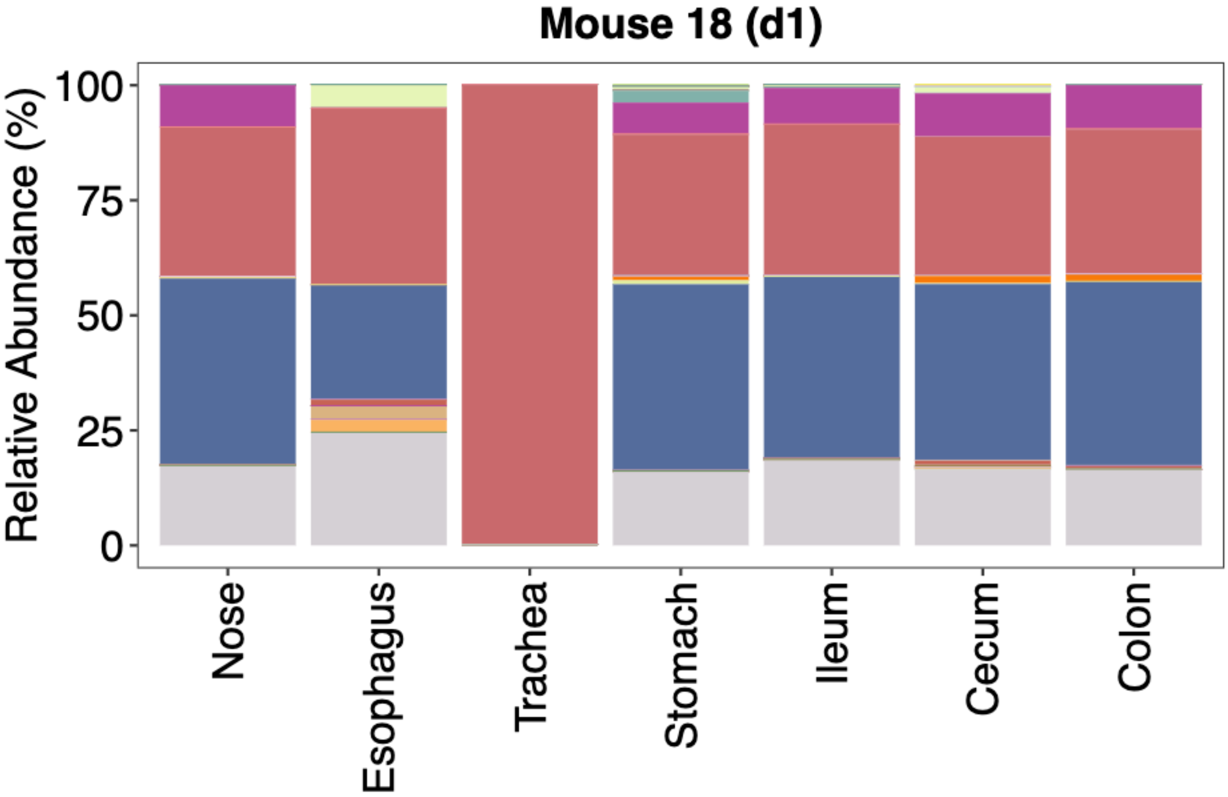

Mouse 18 (d1)
Relative Abundance (%)
100
75
50
25
0
Nose
Esophagus
Trachea
Stomach
Ileum
Cecum
Colon

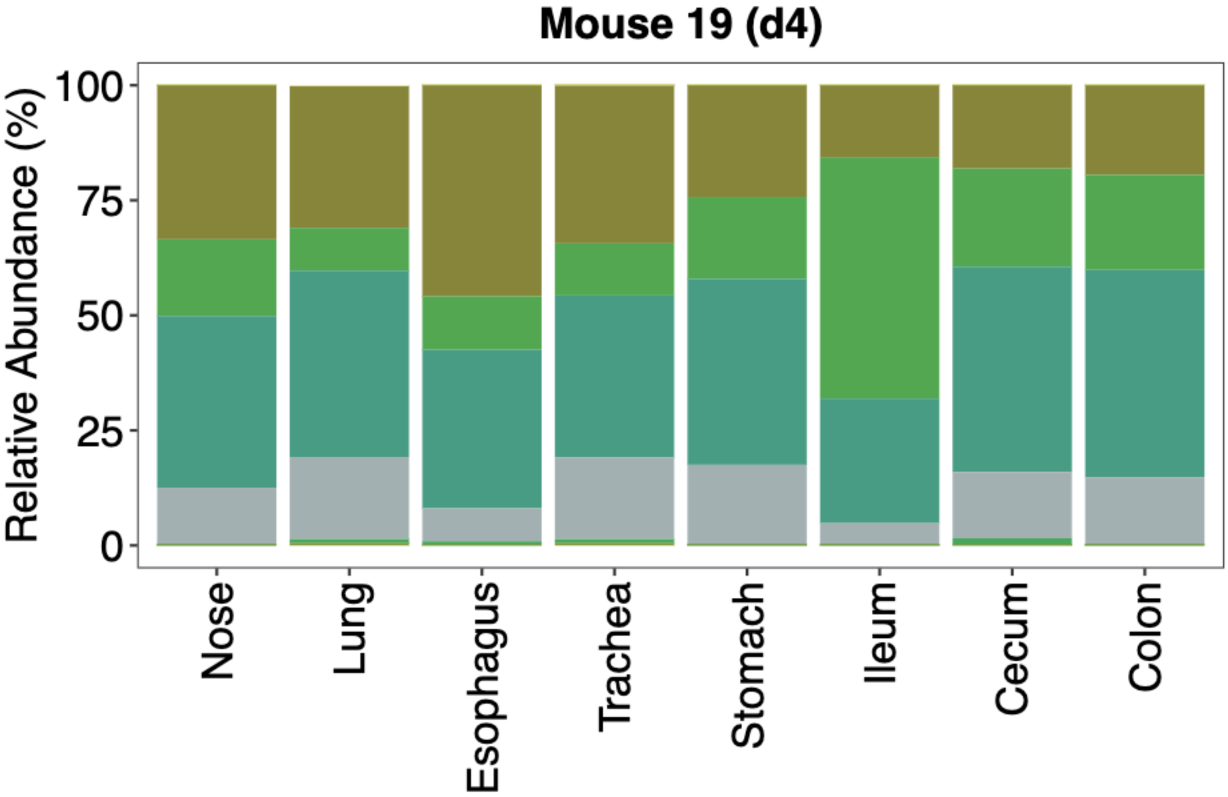

Mouse 19 (d4)
Relative Abundance (%)
100
75
50
25
0
Nose
Lung
Esophagus
Trachea
Stomach
Ileum
Cecum
Colon

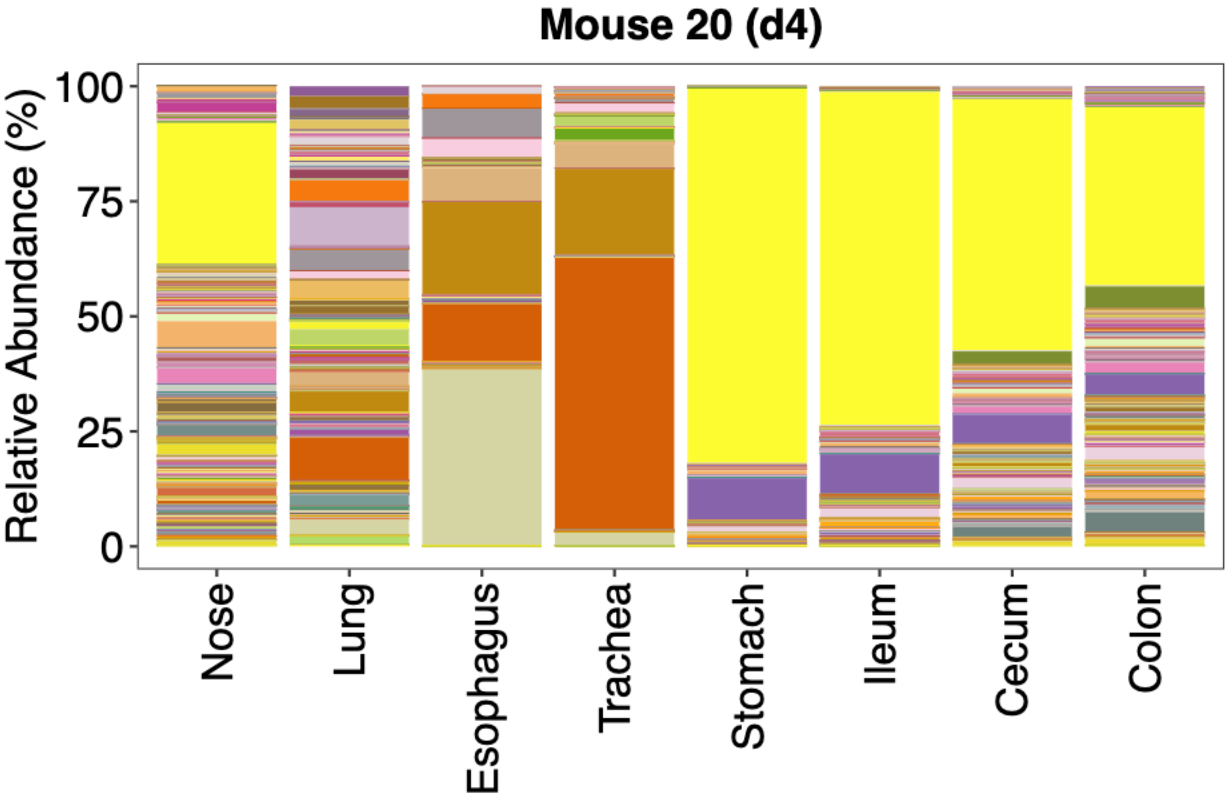

Mouse 20 (d4)
Relative Abundance (%)
100
75
50
25
0
Nose
Lung
Esophagus
Trachea
Stomach
Ileum
Cecum
Colon

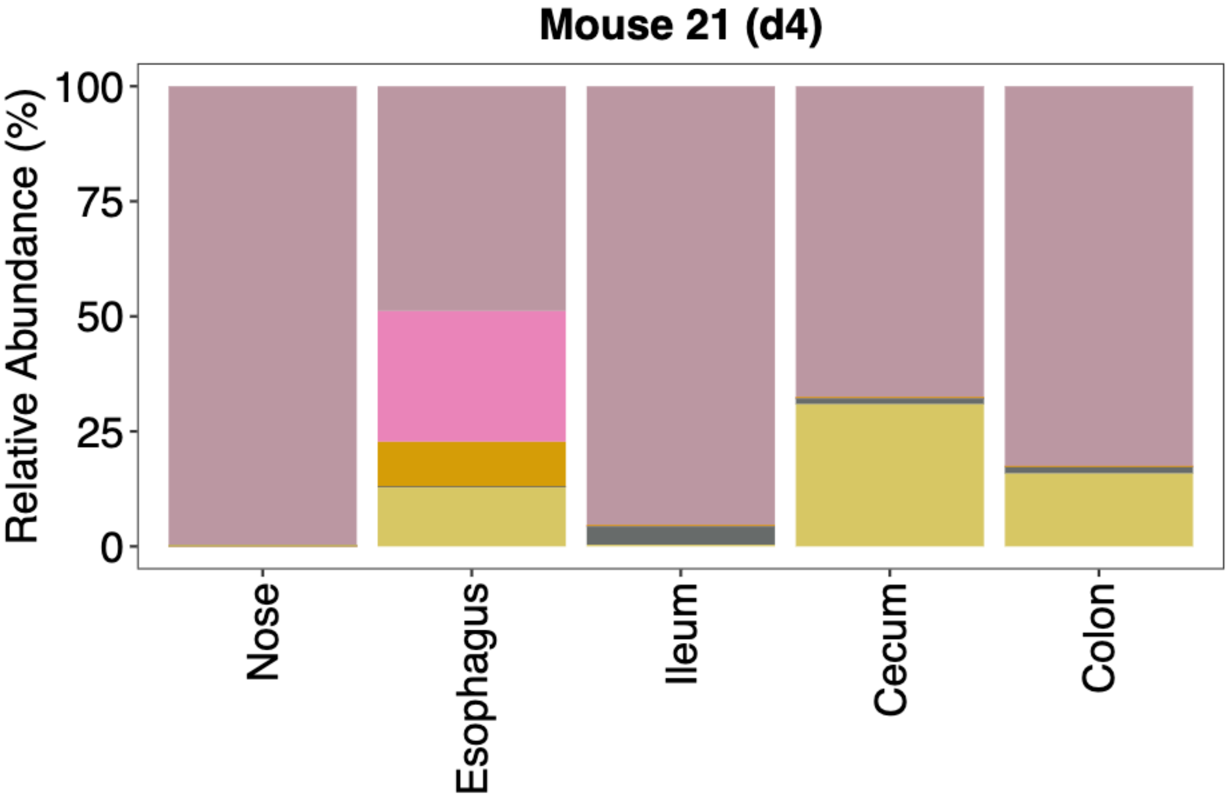

Mouse 21 (d4)
Relative Abundance (%)
100
75
50
25
0
Nose
Esophagus
Ileum
Cecum
Colon

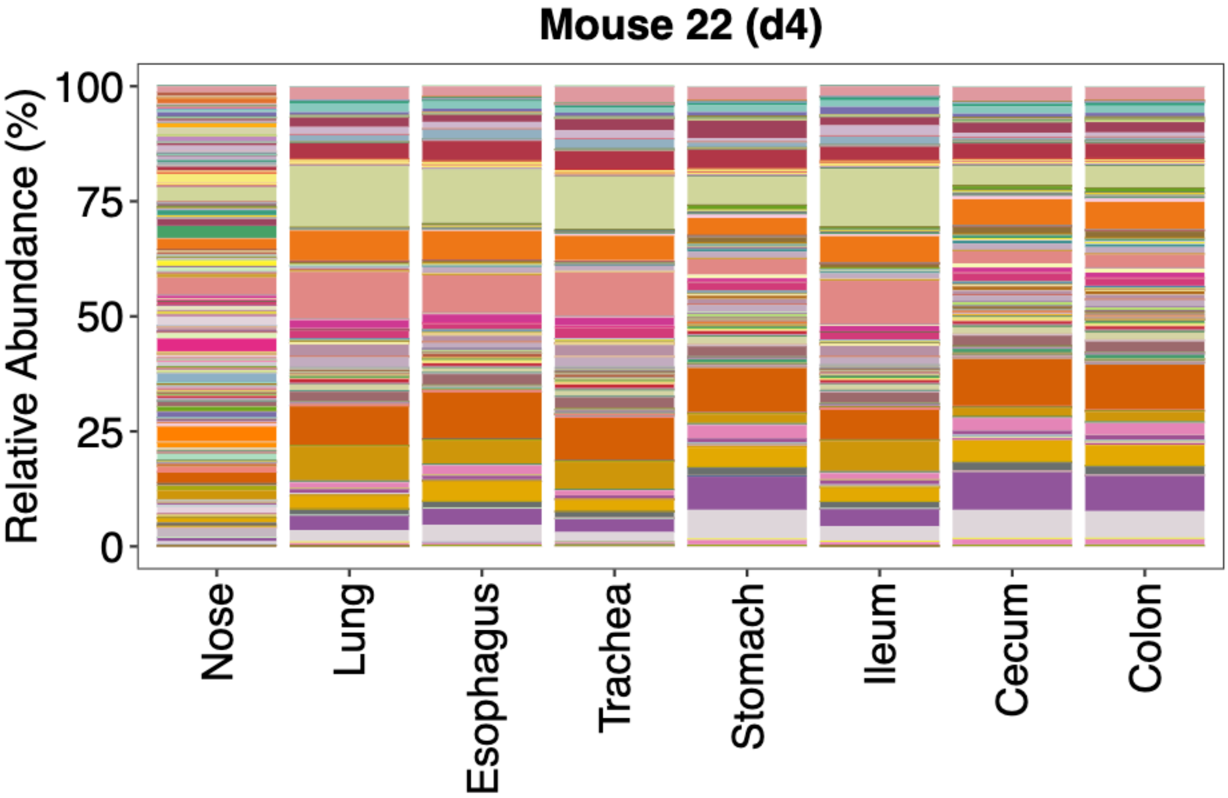

Mouse 22 (d4)
Relative Abundance (%)
100
75
50
25
0
Nose
Lung
Esophagus
Trachea
Stomach
Ileum
Cecum
Colon

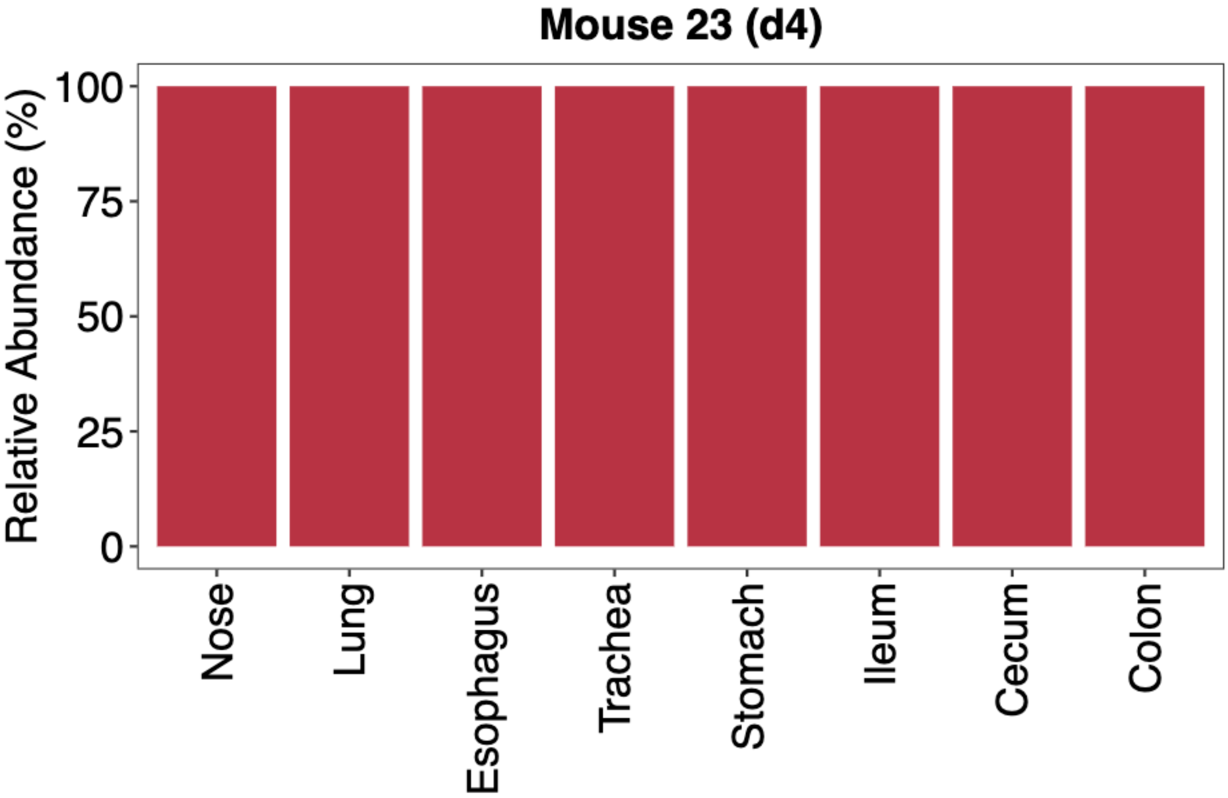


### 5 Session info

The output from running ‘sessionInfo’ is shown below and details all packages and version necessary to reproduce the results in this report.

```r
sessionInfo()
```

```
## R version 4.2.3 (2023-03-15)
## Platform: x86_64-apple-darwin17.0 (64-bit)
## Running under: macOS 27.0.1
##
## Matrix products: default
## BLAS:   /Library/Frameworks/R.framework/Versions/4.2/Resources/lib/libRblas.0.dylib
## LAPACK: /Library/Frameworks/R.framework/Versions/4.2/Resources/lib/libRlapack.dylib
##
## locale:
## [1] en_US.UTF-8/en_US.UTF-8/en_US.UTF-8/C/en_US.UTF-8/en_US.UTF-8
##
## attached base packages:
## [1] stats     graphics  grDevices utils     datasets  methods   base
##
## other attached packages:
## [1] RColorBrewer_1.1-3 dplyr_1.1.4        tidyr_1.3.0        ggplot2_3.4.4
## [5] readxl_1.4.3       knitr_1.45         tinytex_0.49       rmarkdown_2.25
```

```
##
## loaded via a namespace (and not attached):
##  [1] rstudioapi_0.18.0 magrittr_2.0.3    tidyselect_1.2.0  R6_2.6.1
##  [5] rlang_1.1.2       fastmap_1.1.1     highr_0.10        tools_4.2.3
##  [9] grid_4.2.3        gtable_0.3.6      xfun_0.41         cli_3.6.2
## [13] withr_3.0.2       htmltools_0.5.7   yaml_2.3.8        digest_0.6.33
## [17] tibble_3.2.1      lifecycle_1.0.5   purrr_1.0.2       farver_2.1.1
## [21] vctrs_0.6.5       glue_1.6.2        evaluate_1.0.5    labeling_0.4.3
## [25] compiler_4.2.3    pillar_1.11.1     cellranger_1.1.0  generics_0.1.4
## [29] scales_1.4.0      pkgconfig_2.0.3
```
